# Functional Analysis and Structural Modeling of the αNeurexin1–Neuroligin3 Complex at Mouse Hippocampal GABAergic Synapses

**DOI:** 10.64898/2026.12.08.772291

**Authors:** Youngjae Ryu, Daniel M Richards, Divya Sathya, Antonio Santana, Motokazu Uchigashima, Manabu Abe, Takeshi Uemura, Qing Yu, Tomoyuki Yoshida, Michael M Francis, Kensuke Futai

## Abstract

Trans-synaptic protein interactions are essential for neuronal circuit development and functional synapse formation. Neurexins (Nrxns) and Neuroligins (NLs) are among the most studied synapse organizers, localized at pre- and postsynaptic sites, respectively. Previous biochemical and functional studies have shown that Nrxn/NL complexes are regulated by alternative splice insertion at site 4 (AS4) in Nrxn genes, a site present in both long (α) and short (β) Nrxn isoforms. However, it remains unclear whether AS4-dependent functional regulation of Nrxn-NL signaling is shared between α- and βNrxn isoforms or whether distinct Nrxn isoforms differentially control postsynaptic NL function. Here, we combined electrophysiological analyses with AlphaFold3-based structural modeling to determine how αNrxn1 and βNrxn1 regulate NL3-dependent synaptic transmission at vesicular glutamate transporter 3-positive (VGT3+) GABAergic interneuron synapses in the mouse hippocampus. We found that AS4 insertion (AS4+) in αNrxn1, but not βNrxn1, increased inhibitory synaptic transmission with NL3, indicating that AS4 alone is insufficient to confer functional coupling to NL3. Structural modeling predicted that αNrxn1 adopts a distinct extracellular architecture in which the LNS1 and LNS6 domains contribute to the NL3 interaction interface. Complementary functional analyses identified LNS4 as an essential αNrxn1-specific determinant of NL3-dependent synaptic regulation. Comparative structural analyses with *Caenorhabditis elegans* Neurexin1 (NRX-1) and domain-swapping experiments further suggested that the LNS4 domain of αNrxn1 is critical for functional signaling. Together, these findings reveal that AS4-dependent regulation of NL3 requires an αNrxn1-specific structural framework and establish higher-order extracellular architecture as a key mechanism by which neurexin isoform diversity is translated into synapse-specific signaling.

**Significance Statement:** Neurexins (Nrxns) and neuroligins (NLs) are trans-synaptic adhesion molecules that play essential roles in synapse development and function. Although alternative splicing at Nrxn splice site 4 (AS4) is known to regulate Nrxn-NL interactions, how AS4-dependent signaling is translated into synaptic function remains poorly understood. Here, we demonstrate that AS4-dependent regulation of Nrxn-NL3 signaling is specific to αNrxn1, despite both α- and βNrxn1 isoforms containing the same AS4-regulated domain. Combining synaptic physiology with structural modeling, we identify the αNrxn1 LNS4 domain as a critical determinant of functional signaling. Our findings reveal that higher-order extracellular architecture, rather than alternative splicing alone, governs Nrxn-NL communication and provides a structural framework linking Nrxn diversity to synapse-specific function.

## Introduction

Synapse formation and regulation require interactions between pre- and postsynaptic proteins, most notably cell adhesion molecules (CAMs). Neurexins (Nrxns) are a family of presynaptic CAMs encoded by three genes in rodents, *Nrxn1*, *Nrxn2*, and *Nrxn3*, each of which generates multiple isoforms through alternative promoters, long α-isoforms, short β-isoforms, and a γ-isoform specific to *Nrxn1*, resulting in a diverse repertoire of proteins with distinct extracellular domain architectures and synaptic functions (Tabuchi and Sudhof, 2002; Sterky et al., 2017). The α-isoforms contain six laminin/neurexin/sex hormone-binding globulin (LNS) domains and three EGF-like repeats, while the β-isoforms possess a unique N-terminal domain and share the sixth LNS domain with α-isoforms. All three genes undergo six alternative splicing sites (AS1–AS6), generating thousands of potential isoforms that contribute to synaptic specificity and functional diversity (Puschel and Betz, 1995; Ullrich et al., 1995; Missler et al., 1998; Gorecki et al., 1999; Schreiner et al., 2014; Treutlein et al., 2014). Among these, alternative splicing at site 4 (AS4) plays a critical role in regulating the binding affinity of Nrxns to postsynaptic receptors, like Neuroligins (NLs). Inclusion of the AS4 insert regulates the interaction between Nrxns and NLs, underlying the synapse formation and function in an activity- and cell-type-specific manner. Recent studies, including our own, have revealed cell-type-specific expression and splicing patterns of Nrxns, suggesting that Nrxn isoform diversity encodes input-specific synaptic properties across excitatory and inhibitory circuits (Fuccillo et al., 2015; Uchigashima et al., 2020b).

Neuroligins (NLs) are a family of postsynaptic CAMs encoded by four genes in rodents, *NL1*, *NL2*, *NL3*, and *NL4*, which produce transmembrane proteins characterized by extracellular cholinesterase-like domains and intracellular PDZ-binding motifs. NLs form trans-synaptic complexes with presynaptic Nrxns to regulate synapse specification, maturation, and function. Each NL isoform exhibits distinct subcellular localization: NL1 is enriched at excitatory synapses, NL2 at inhibitory, dopaminergic, and cholinergic synapses, and NL4 at glycinergic synapse (Song et al., 1999; Varoqueaux et al., 2004; Hoon et al., 2011; Takacs et al., 2013; Uchigashima et al., 2016). NL3 is uniquely positioned for functional regulation of both excitatory and inhibitory synapses, suggesting a dual role in regulating synaptic balance (Budreck and Scheiffele, 2007; Baudouin et al., 2012; Uchigashima et al., 2020a).

Nrxn/NL interactions are highly dependent on the structural features of Nrxn isoforms, specifically the size of the ectodomain (α vs. β isoforms) and the presence or absence of splice insertions at AS4 (AS4±), as well as on NL splicing, particularly at splice site B in NL1. For example, NL1 splice variants containing the site B insertion exhibit higher binding affinity for βNrxn1 lacking the AS4 insert (βNrxn1 AS4-) compared to βNrxn1 AS4+, which includes the splice insertion at AS4 (Boucard et al., 2005; Reissner et al., 2008; Koehnke et al., 2010). These splice variant-dependent interactions modulate synaptic specificity, strength, and function. Importantly, AS4 exists in both α and β Nrxn isoforms. Therefore, if AS4 were the sole determinant of NL binding, αNrxn AS4+ and βNrxn AS4+ should interact with NLs in a similar fashion despite major differences in extracellular domain architecture. However, structural and functional comparisons of α- and βNrxns in the context of NL binding and function remain unexplored. While the structures of individual Nrxn and NL extracellular domains have been solved, structural data for αNrxn/NL complexes are lacking, likely due to the extended extracellular regions of αNrxns compared to βNrxns (Arac et al., 2007; Miller et al., 2011; Hara et al., 2014).

In the present study, we show that αNrxn1 AS4+, but not αNrxn1 AS4− or βNrxn1 AS4±, overexpressed in vesicular glutamate transporter 3-expressing (VGT3+) cholecystokinin-positive (Cck+) interneurons, enhances inhibitory synaptic transmission onto NL3-overexpressing hippocampal CA1 pyramidal neurons. Computational modeling combined with electrophysiology analysis reveals that the LNS4 and LNS6 AS4+ domains of αNrxn1 provide critical docking surfaces for NL3. These results suggest that αNrxn1 possesses unique extracellular structural features absent in βNrxns, enabling specialized trans-synaptic signaling and expanding the functional diversity of Nrxn-mediated synapse organization.

## Results

### Presynaptic αNrxn1 AS4+, but not βNrxn1 AS4+, couples with postsynaptic NL3Δ to regulate VGT3+ interneuron-mediated inhibitory transmission in hippocampal CA1

Our previous work demonstrated that NL3Δ, the predominant NL3 splice isoform expressed in hippocampal CA1 pyramidal neurons and lacking both A1 and A2 splice insertions, regulates GABAergic inhibitory synaptic transmission in mouse hippocampal organotypic slice cultures(Uchigashima et al., 2020a). We further showed that NL3 localizes postsynaptically opposite VGT3+ inhibitory terminals and controls VGT3+ interneuron-mediated synaptic transmission (Uchigashima et al., 2020b). Importantly, VGT3+ interneurons selectively express αNrxn1 AS4+ compared with other interneuron subtypes, such as parvalbumin- and somatostatin-positive interneurons. Consistent with this, we found that αNrxn1 AS4+, but not αNrxn1 AS4-, was able to enhance inhibitory synaptic transmission with postsynaptic NL3Δ overexpressing CA1 pyramidal neurons.

Because AS4 resides within the LNS6 domain, a region shared by both α- and βNrxn (**Figure 1A**), we next asked whether βNrxn AS4+ could also regulate VGT3+ interneuron-mediated inhibitory synaptic transmission via postsynaptic NL3Δ. To test this, we pursued a rescue approach by expressing specific *Nrxn* isoforms in VGT3+ neurons that lack all three Nrxn genes. Using electroporation of hippocampal slice cultures prepared from VGT3+ neuron-specific triple *Nrxn* knockouts expressing the TdTomato reporter (Nrxn1/2/3^f/f^/VGT3^cre^/TdTomato: NrxnTKO/VGT3/RFP) (Keener et al., 2020b, a), we introduced tagBFP and HA-tagged Nrxn1 (HA-Nrxn1) into VGT3/RFP NrxnTKO neurons and NL3Δ together with EGFP into nearby pyramidal neurons. Two days after transfection, we performed triple whole-cell recordings from Nrxn-transfected (RFP+ and BFP+) and -untransfected (RFP+) VGT3+ Nrxn TKO neurons, and NL3Δ-transfected CA1 pyramidal neuron (EGFP+) (**Figure 1B**). We induced action potentials in transfected and untransfected presynaptic VGT3+ neurons to elicit inhibitory transmitter release, and recorded unitary inhibitory postsynaptic currents (uIPSCs) from CA1 pyramidal neurons. Consistent with our prior findings, we found that the average uIPSC amplitude was significantly increased in recordings from NL3Δ postsynaptic pyramidal neurons following presynaptic stimulation of presynaptic VGT3/RFP NrxnTKO interneurons overexpressing αNrxn1 AS4+ compared with stimulation of untransfected control VGT3/RFP NrxnTKO neurons (**Figure 1C**). In contrast, presynaptic αNrxn1 AS4-/tagBFP expression failed to increase uIPSC amplitude, confirming that the AS4 insertion is critical for αNrxn1/NL3Δ-mediated inhibitory synapse regulation. Transfection of tagBFP into VGT3/RFP neurons also did not alter inhibitory synaptic transmission. Next, we tested whether AS4 inserted βNrxn1 is capable of increasing uIPSC through the interaction with postsynaptic NL3Δ (**Figure 1D**). Strikingly, neither βNrxn1 AS4+ nor βNrxn1 AS4- enhanced uIPSC amplitude, suggesting that the AS4 insertion alone is insufficient to increase functional coupling. Structural components specific to αNrxn1 therefore appear required in combination with the AS4 insertion for functional coupling with postsynaptic NL3Δ.

**Figure 1.**
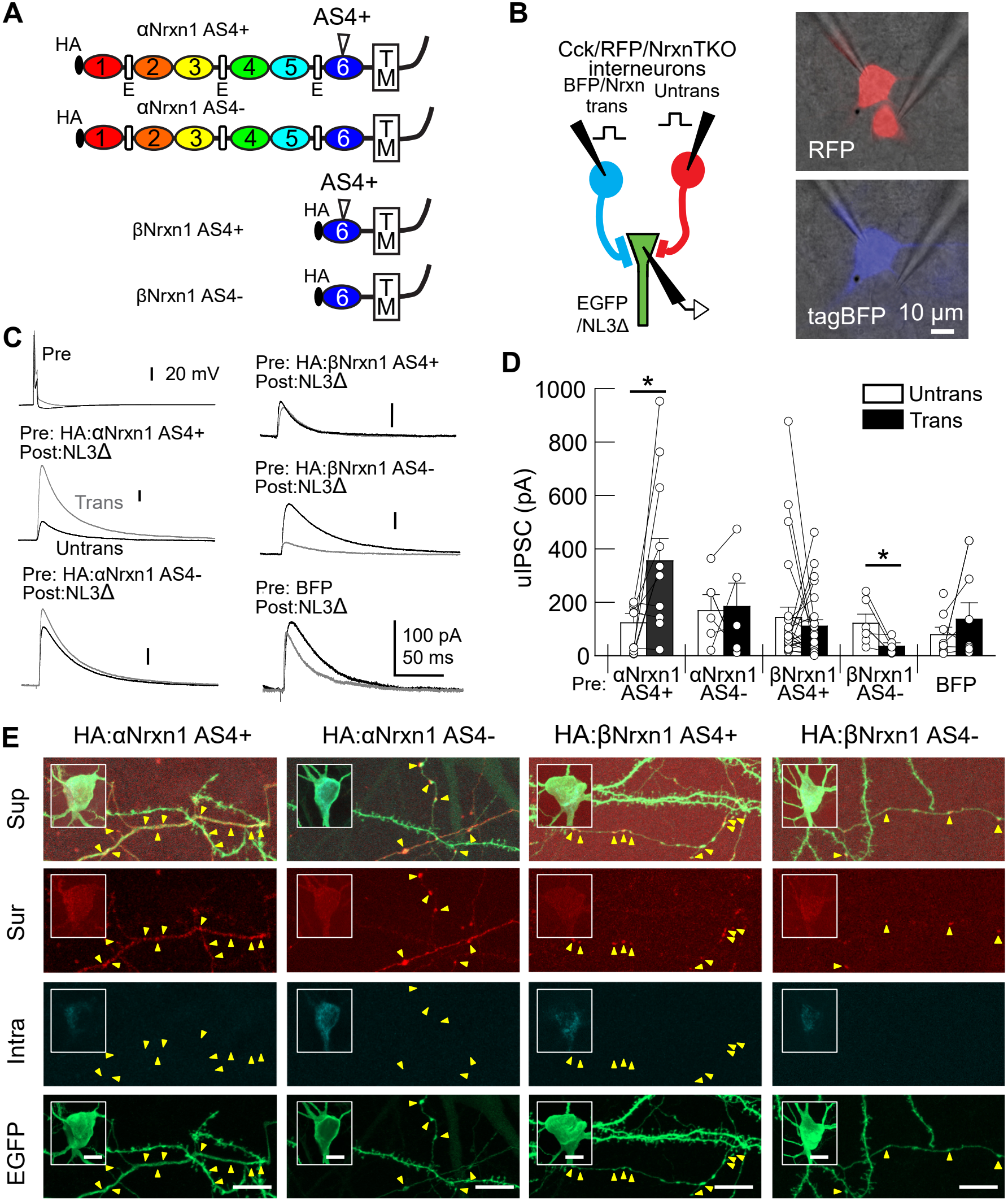
An αNrxn1+AS4/NL3Δ, but not αNrxn1-AS4 and βNrxn1±AS4, synaptic code enhances VGT3+ inhibitory synapse transmission. **(A)** Schematic diagram of simplified Nrxn1 structures. Colored domains with numbers represent the six LNS and three EGF (E) domains. HA: HA-tag, TM: transmembrane domain. **(B–D)** Effect of pre- and postsynaptic overexpression of αNrxn1 and NL3Δ, respectively, on unitary inhibitory synaptic transmission in organotypic slice cultures prepared from VGT3/NrxnTKO/RFP mice. **(B)** Configuration of triple whole-cell recording (left top), superimposed fluorescent and Nomarski images (right top). (Bottom) Individual fluorescence and Nomarski images of TdTomato (left) and tagBFP (right). **(C)** Nrxns and NL3Δ were transfected in TdTomato-positive and CA1 pyramidal neurons, respectively, by electroporation. Averaged sample uIPSC traces evoked by BFP/HA:Nrxn1-transfected (gray) and -untransfected (black) VGT3+ neurons were superimposed. **(D)** Summary of uIPSC amplitude. Numbers of cell pairs: HA:αNrxn1 AS4+ (12 pairs/8 mice), HA:αNrxn1 AS4- (7/4), HA:βNrxn1 AS4+ (27/11), HA:βNrxn1 AS4- (8/5), and BFP (17/9) at VGT3+ synapses. The number of tested slice cultures is the same as that of cell pairs. Mann–Whitney U test. **(E)** Triple immunofluorescence for surface HA (Sur, red), intracellular HA (Intra, cyan), and EGFP in the neurons expressing HA:αNrxn1 AS4+, HA:αNrxn1 AS4-, HA:βNrxn1 AS4+, and HA:βNrxn1 AS4- proteins. Note that all Nrxn1 isoforms were preferentially targeted to axonal segments (yellow arrowheads). Faint but clear intracellular HA:Nrxn signals were detected in the cell bodies but not in the axons. Scale bars, 10 µm.

Importantly, surface staining against electroporated HA-Nrxns showed that all HA-Nrxn1 isoforms were expressed on the axonal surface (**Figure 1E).** These findings support that the HA-Nrxns are present in axonal terminals and argue that the lack of functional synapse formation in αNrxn1 AS4- and βNrxn AS4±-expressing VGT3+ interneurons does not arise due to a failure in Nrxn1 localization. Taken together, our findings suggest that only the αNrxn1 AS4+ isoform forms functional inhibitory synapses with postsynaptic NL3Δ.

### Structural modeling identifies αNrxn1 LNS1 and LNS6 AS4+ domains are proximal to NL3Δ

Our functional analysis demonstrated that the AS4 insertion in the Nrxn1 LNS6 domain is necessary but not sufficient to form functional inhibitory synapses with postsynaptic NL3Δ. Based on these findings, we hypothesize that the extracellular domains of αNrxn1, particularly spanning LNS1 through LNS5, play a critical role in functional coupling between presynaptic αNrxn1 AS4+ and postsynaptic NL3Δ. While partial bovine αNrxn1 structures (LNS2–LNS6) have been solved by multiple groups (Comoletti et al., 2010; Bangash et al., 2011; Chen et al., 2011; Miller et al., 2011; Hara et al., 2014), the structure of the full αNrxn1-NL complex remains unknown. To address this gap, we modeled the αNrxn1/NL3 complex using AlphaFold3 to predict domains required for interaction (**Figure 2**). First, we aligned AlphaFold3-generated monomer structures of mouse αNrxn1 AS4+ and NL3Δ against corresponding crystallographic data. The Root Mean Square Deviations (RMSD) obtained by PyMOL validated the Alphafold3 based structural simulation for both αNrxn1 and NL3 (RMSD between bovine αNrxn1 (PDB ID: 3QCW) and mouse αNrxn1 AS4+: 1.51 Å (RMSD_3QCW vs αNrxn1 AS4+_: 1.51 Å); mouse NL3 (7CEE) and mouse NL3Δ: 0.35 Å (RMSD_7CEE vs NL3Δ_: 0.35 Å) (**Figure 2A and B**). Next, to identify potential αNrxn1 AS4+ interfaces involved in complex formation with NL3Δ, we modeled the extracellular domains of αNrxn1 AS4+ and NL3Δ using AlphaFold3 and analyzed predicted contacts between NL3Δ and individual αNrxn1 domains (**Figure 2C**). To account for variability in AlphaFold3 predictions, 15 independent models were generated using three random seeds and five diffusion samples per seed. Analysis of residues located within 5.0 Å of NL3Δ across the 15 models revealed that the LNS6 domain most consistently contacted NL3Δ, with additional contacts observed within LNS1 (**Figure 2D**). In contrast, predicted contacts involving LNS3 and LNS4 were infrequent, whereas LNS2 exhibited little or no interaction with NL3Δ. Together, these analyses suggest that LNS6 and LNS1 constitute the principal NL3Δ interaction surfaces in the predicted αNrxn1-NL3Δ complex. Because the AS4-containing LNS6 domain is shared by both αNrxn1 and βNrxn1, LNS1 emerged as a candidate αNrxn1-specific domain that may contribute to functional coupling with NL3Δ.

**Figure 2.**
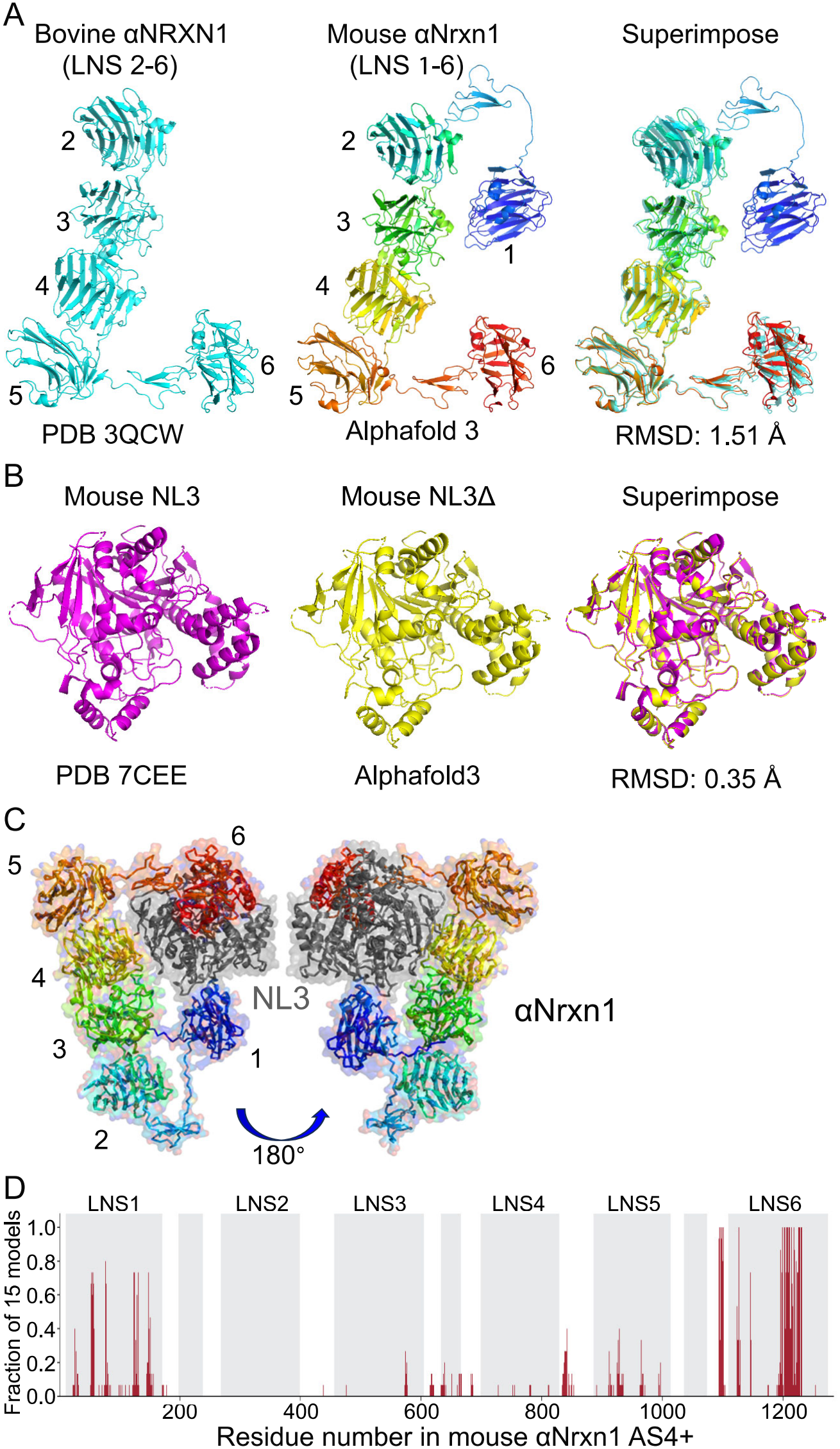
Computational structural analysis of αNrxn1 AS4+/NL3Δ complex. **(A)** Structural similarity of bovine αNrxn1 LNS2–6 domains (PDB 3QCW, left, light blue) with mouse αNrxn1 LNS1–6 simulated by AlphaFold3 (middle, rainbow), showing a high degree of structural similarity. The PDB 3QCW and AlphaFold3-predicted models are overlaid (right), with the reported root mean square deviation (RMSD) values indicated. **(B)** Structure of mouse NL3 (PDB 7CEE) and structural model of NL3Δ simulated by AlphaFold3 (middle). The PDB 7CEE and AlphaFold3-predicted model are overlaid (right) with RMSD. **(C)** Co-folded model of αNrxn1 and NL3Δ are presented at three different angles. **(D)** Predicted NL3Δ interaction sites across the mouse αNrxn1 AS4+ extracellular domain. Fraction of the 15 co-folded AlphaFold3 models in which individual αNrxn1 AS4+ residues were located within 5.0 Å of NL3Δ. Gray boxes indicate the LNS domain cores (LNS1-LNS6). Contact frequency is plotted according to residue numbering within each construct. Predicted contacts were concentrated within the LNS6 domain and, to a lesser extent, the LNS1 domain in both proteins.

### LNS4, but not LNS1, domain is required for αNrxn1/NL3Δ-mediated inhibitory synaptic transmission at VGT3+ GABAergic synapses

To determine the critical LNS domains of αNrxn1 for the functional coupling with NL3Δ, we expressed mutant αNrxn1 AS4+ isoforms lacking specific LNS domains in VGT3+ NrxnTKO interneurons and recorded uIPSCs from NL3Δ overexpressing pyramidal neurons (**Figure 3A-C**). The αNrxn1 AS4+-mediated enhancement of uIPSC amplitude still occurred with deletion of either the LNS1 domain alone (αNrxn1ΔLNS1 AS4+) or with combined deletion of the LNS1, 2 and 3 domains (αNrxn1ΔLNS1-3 AS4+), indicating that the LNS1, 2 and 3 domains are dispensable. In contrast, combined deletion of the LNS1-4 domains (αNrxn1ΔLNS1-4 AS4+) eliminated this enhancement. Deletion of LNS1-5 domains (αNrxn1ΔLNS1-5 AS4+), structurally similar to βNrxn1 AS4+, also failed to enhance uIPSCs. All four deletion mutants were localized at axonal tracks (**Figure 3D**), suggesting that the lack of αNrxn1 function in αNrxn1ΔLNS1-4 AS4+ and αNrxn1ΔLNS1-5 AS4+ deletion mutants is not due to dysregulated membrane expression. These results suggest LNS4 as a functionally critical αNrxn1-specific domain for forming a functional complex with NL3Δ at VGT3+ interneuron-mediated GABAergic synapses.

**Figure 3.**
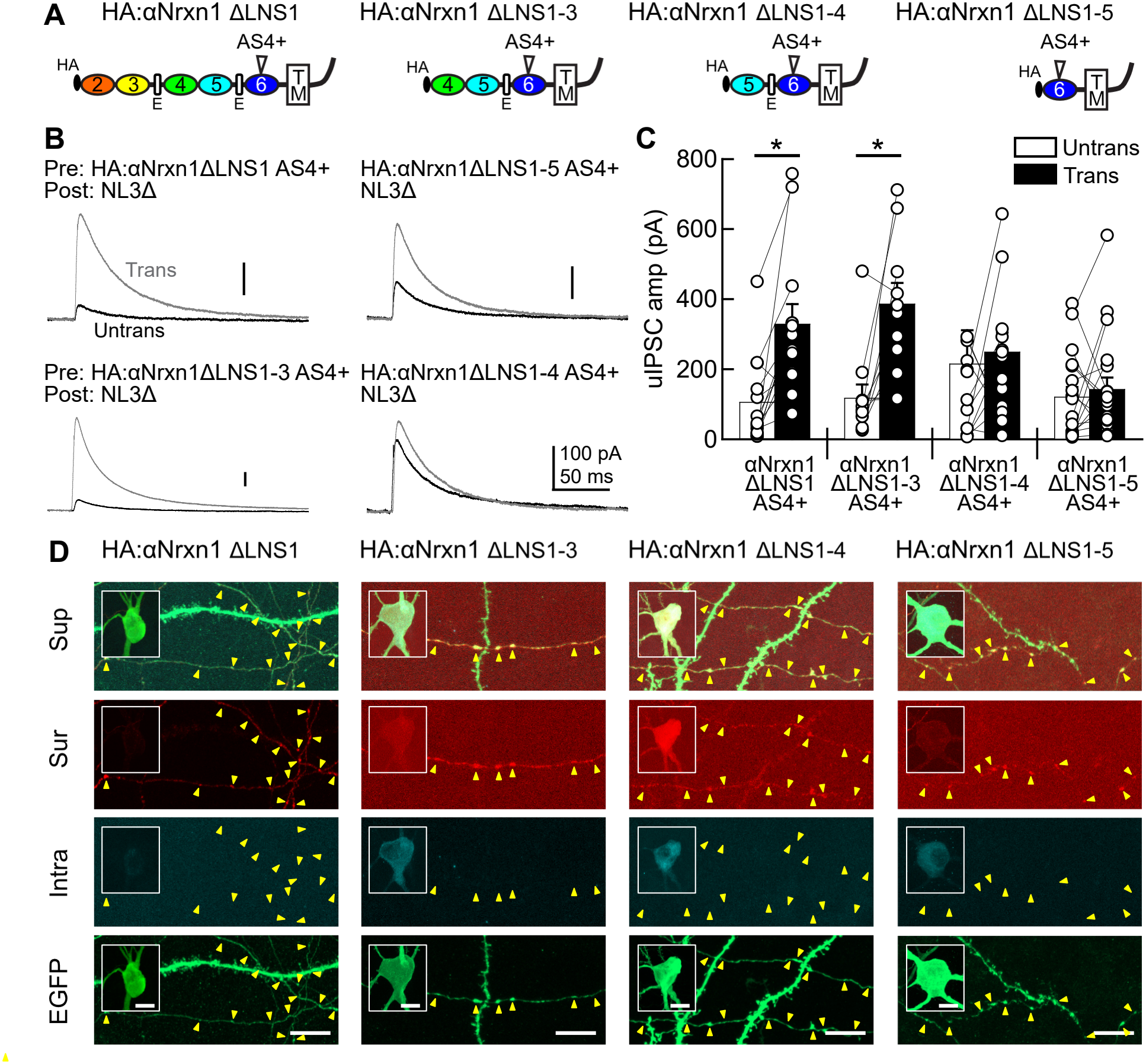
LNS4 domain is critical for the formation of functional inhibitory synapses with postsynaptic NL3Δ. **(A)** Schematic diagram of αNrxn1 AS4+ deletion mutants. Colored domains with numbers represent the six LNS and three EGF (E) domains. HA: HA-tag, TM: transmembrane domain. **(B)** Averaged sample uIPSC traces induced by HA-Nrxn1 LNS domain deletion mutant transfected (gray) and untransfected (black) neurons. **(C)** Summary of uIPSC amplitude. Number of cell pairs: HA:αNrxn1ΔLNS1 AS4+ (13 pairs/7 mice), HA:αNrxn1ΔLNS1-3 AS4+ (11/3), HA:αNrxn1ΔLNS1-4 AS4+ (16/5), and HA:αNrxn1ΔLNS1-5 AS4+ (19/8) at VGT3+ synapses. The number of tested slice cultures is the same as that of cell pairs. Mann–Whitney U test. **(D)** Triple immunofluorescence for surface HA (red), intracellular HA (cyan), and EGFP in the neurons expressing HA:αNrxn1ΔLNS1 AS4+, HA:αNrxn1ΔLNS1-3 AS4+, HA:αNrxn1ΔLNS1-4 AS4+, and HA:αNrxn1ΔLNS1-5 AS4+. Note that all Nrxn1 isoforms were preferentially targeted to axonal tracks (yellow arrowheads). Scale bars, 10 µm.

### The nematode NRX-1 extracellular domain adopts a C-shaped structure and does not form functional inhibitory synapses with postsynaptic NL3Δ

What structural feature makes the LNS4 domain unique, and how does this domain contribute to the docking interface with NL3Δ? Although the number of Nrxn genes varies across species, the overall domain organization, consisting of six LNS with three EGF domains, remains highly conserved. Despite this conservation, accumulating evidence suggests that invertebrate Nrxn proteins, such as *Caenorhabditis elegans (C. elegans)* neurexin 1 (cNRX-1), fail to bind NL (Nawrocka et al., 2026), and presynaptic cNRX-1 performs its functions independent of postsynaptic NL (Kurshan et al., 2018; Philbrook et al., 2018; Oliver et al., 2022a, b; Muirhead et al., 2024). These observations raise the possibility that structural divergence between vertebrate and invertebrate neurexins underlies their distinct functional properties.

To address this question, we modeled the extracellular domain of cNRX-1 using AlphaFold3 and compared it with mouse αNrxn1 AS4+ (**Figure 4**). As above, 15 independent models were generated for each protein using three random seeds and five diffusion samples per seed. Remarkably, the predicted cNRX-1 structure differed greatly from mouse αNrxn1 AS4+. In contrast to the L-shaped configuration of mouse αNrxn1 AS4+, cNRX-1 formed a C-shaped structure (**Figure 4A**, **Table 1**). To quantify this conformational difference, we measured the angle at LNS4, defined by the relative positions of the LNS2-3 block and LNS6. Mouse αNrxn1 AS4+ exhibited an angle of 97° (range: 95-148°), whereas cNRX-1 exhibited a substantially smaller angle of 54° (39-62°), with no overlap between the two distributions. These observations indicate that αNrxn1 and cNRX-1 differ not only in overall appearance but also in the global organization of their extracellular domains.

**Figure 4.**
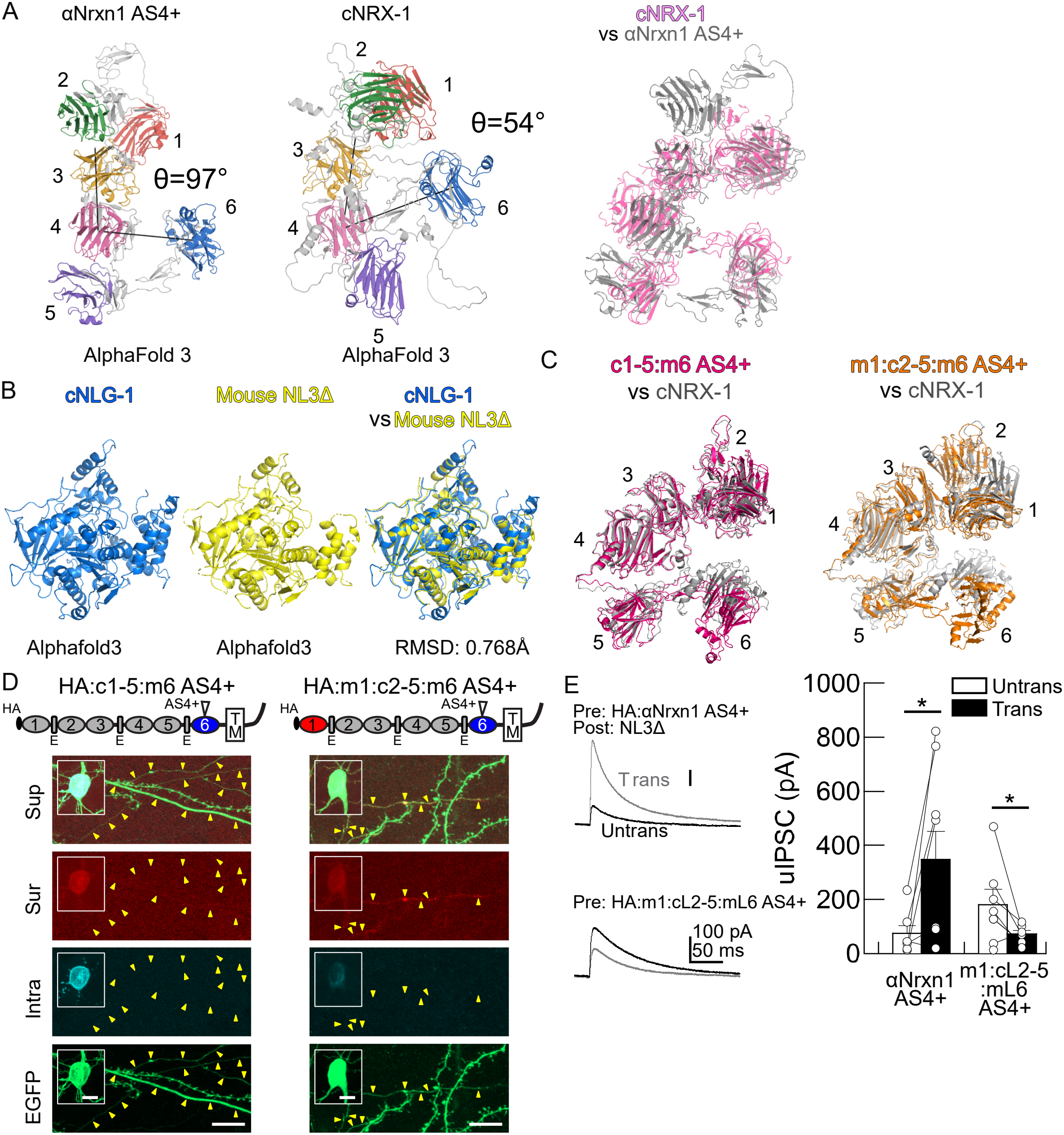
*C. elegans* Nrxn forms c-shaped structure and is not able to form functional synapses with postsynaptic NL3Δ. **(A)** Structural comparison of mouse αNrxn1 AS4+ (left), *C. elegans* neurexin (cNRX-1, middle) and superimposed cNRX-1 and αNrxn1 AS4+ (right)by AlphaFold3. **(B)** Structures of *C. elegans* neuroligin1 (cNLG-1, left, blue) and mouse NL3Δ (middle, yellow) simulated by AlphaFold3. The superimposed model of cNLG-1 and NL3Δ indicates striking structural similarity (right). **(C)** Structural similarities of two chimeric Nrxn1s between cNRX-1 (gray) and chimeras that consist of *C. elegans* LNS1-5 and mouse LNS6 AS4+ (c1-5:m6 AS4+, left) or mouse LNS1, *C. elegans* LNS2-5, and mouse LNS6 AS4+ (m1:c2-5:m6 AS4+, right). **(D)** Triple immunofluorescence for surface HA (red), intracellular HA (cyan), and EGFP in the neurons expressing HA:c1-5:m6 AS4+ (left) and HA:m1:c2-5:m6 AS4+ (right). Note that HA:m1:c2-5:m6 AS4+, but not HA:c1-5:m6 AS4+, is preferentially targeted to axonal tracks (yellow arrowheads). Scale bars, 10 µm. **(E)** *Left*, averaged sample uIPSC traces induced by HA:m1:c2-5:m6 AS4+ chimeric mutant transfected (gray) and untransfected (black) neurons. *Right*, summary of uIPSC amplitude. αNrxn1 AS4+ data from Fig. 1 also presented for the purpose of comparison. Number of cell pairs: HA:αNrxn1 AS4+ (9 pairs/6 mice) and HA:m1:c2-5:m6 AS4+ (7/4). The number of tested slice cultures is the same as that of cell pairs. Mann–Whitney U test.

**Table 1.** Structural comparison of αNrxn1, cNRX-1, and neurexin chimeras predicted by AlphaFold3 and PyMOL. Fifteen AlphaFold3 models were generated for each construct. The angle at LNS4 was used to quantify overall ectodomain organization. The LNS2-LNS4 block RMSD reflects local structural differences within the central region of the ectodomain, whereas the LNS1-LNS6 RMSD reflects differences in overall extracellular organization relative to wild-type αNrxn1. RMSD among own models represents the variability among the 15 AlphaFold3 predictions generated from the same amino acid sequence. Values are presented as median (range). Note that the cLNS4:αNrxn1 AS4+ chimera displayed the largest conformation change in overall ectodomain organization among the single-domain substitution constructs while maintaining a highly similar LNS2-LNS4 core structure.

| Nrxn1 mutants | models | angle at LNS4 ° | RMSD to αNrxn1<br>LNS2-LNS4 block, Å | RMSD to αNrxn1<br>LNS1-LNS6, Å | RMSD among own models<br>LNS1-LNS6, Å |
|---|---|---|---|---|---|
| αNrxn1 AS4+ | 15 | 97 (95-148) | --- | --- | 1.5 (0.4-23.5) |
| cNRX-1 | 15 | 54 (39-62) | 1.8 (1.4-3.0) | 26.1 (20.2-37.0) | 3.2 (1.4-15.7) |
| c1-5:m6 | 15 | 61 (41-77) | 1.8 (1.5-2.6) | 27.8 (21.1-39.5) | 2.7 (0.7-16.0) |
| m1:c2-5:m6 | 15 | 59 (47-72) | 2.0 (1.5-8.6) | 28.1 (17.5-49.1) | 9.0 (2.2-31.0) |
| cLNS1:αNrxn1 AS4+ | 15 | 96 (92-148) | 0.3 (0.1-0.9) | 1.4 (0.4-29.9) | 1.2 (0.4-10.9) |
| cLNS2:αNrxn1 AS4+ | 15 | 89 (83-99) | 12.7 (1.5-15.8) | 20.2 (7.1-47.5) | 1.6 (0.6-12.4) |
| cLNS3:αNrxn1 AS4+ | 15 | 143 (67-149) | 1.1 (0.7-16.1) | 12.9 (0.9-36.4) | 7.9 (0.9-30.5) |
| cLNS4:αNrxn1 AS4+ | 15 | 38 (22-57) | 0.6 (0.3-1.4) | 35.4 (13.4-53.9) | 15.5 (3.5-37.7) |

Because the overall conformations of the two proteins were markedly different, direct comparison of the complete extracellular domains may provide little structural insight. Therefore, we also aligned corresponding individual LNS domains and quantified the displacement of the remaining domains following each alignment (**Table 2**). Importantly, although each cNRX-1 LNS domain could be superimposed closely on its mouse counterpart (0.6–0.9 Å), alignment of any individual domain resulted in displacement of the remaining domains by tens of ångströms, indicating that the two proteins share highly similar domain folds but differ substantially in their overall domain organization. In contrast, mouse NL3Δ and *C. elegans* neuroligin (cNLG-1) are structurally very similar (RMSD_NL3Δ vs cNLG-1_: 0.77 Å, **Figure 4B**). These findings suggest that a divergence in Nrxn structure, rather than NL structure, may contribute to an inability of cNRX-1 to form functional complexes with cNLG-1 (Kurshan et al., 2018; Philbrook et al., 2018; Oliver et al., 2022a, b; Muirhead et al., 2024).

**Table 2.** Domain-specific structural comparison between mouse αNrxn1 AS4+ and cNRX-1 predicted by AlphaFold3. Fifteen independent AlphaFold3 models were generated for both cNRX-1 and mouse αNrxn1 using three random seeds and five diffusion samples per seed. Each cNRX-1 model was structurally superimposed onto each mouse αNrxn1 model (225 model pairs total) using the Cα atoms of a single LNS domain. The value in parentheses following each anchor domain indicates the RMSD of the aligned domain. After superposition, the distance between the centers of mass of corresponding LNS domains in cNRX-1 and mouse αNrxn1 was measured. Values are reported in ångströms (Å) as median (range) across all 225 model pairs. Diagonal values are near zero because the corresponding domain was used for alignment. Shaded cells indicate the LNS2-LNS4 region. Despite strong structural conservation of individual LNS domains (0.6-0.9 Å RMSD), large displacements among non-aligned domains indicate substantial differences in the overall extracellular organization of cNRX-1 and mouse αNrxn1.

| Anchor domain (fit RMSD) | →LNS1, A | →LNS2, A | →LNS3, A | →LNS4, A | →LNS5, A | →LNS6, A |
|---|---|---|---|---|---|---|
| Fit on LNS1 (0.7 Å) | 3 (3-3) | 73 (48-78) | 42 (24-59) | 51 (25-76) | 58 (17-104) | 44 (7-134) |
| LNS2 (0.9 Å) | 71 (29-79) | 0 (0-0) | 52 (50-54) | 88 (81-92) | 88 (75-102) | 81 (38-137) |
| LNS3 (0.6 Å) | 61 (24-70) | 26 (23-29) | 2 (2-3) | 2 (2-3) | 36 (32-50) | 91 (74-118) |
| LNS4 (0.9 Å) | 59 (24-68) | 27 (23-31) | 3 (2-4) | 2 (2-2) | 36 (32-48) | 89 (72-117) |
| LNS5 (0.8 Å) | 97 (58-169) | 133 (108-140) | 69 (49-76) | 32 (18-39) | 2 (2-2) | 71 (7-93) |
| LNS6 (0.6 Å) | 84 (42-177) | 95 (56-153) | 81 (41-114) | 71 (8-100) | 57 (3-64) | 5 (4-5) |

To test this hypothesis experimentally, we assessed whether the cNRX-1 extracellular domain could regulate inhibitory synaptic transmission with postsynaptic NL3Δ. Because the *C. elegans nrx-1* gene lacks the AS4 site within LNS6, we generated a chimeric αNrxn1, fusing C. *elegans* LNS1-5 domains with mouse LNS6 AS4+ and the remaining transmembrane and intracellular regions (cLNS1-5:mLNS6 AS4+). AlphaFold3 modeling predicted that this chimera closely resembled cNRX-1 extracellular structure (**Figure 4C**). Consistent with this prediction, the LNS4 angle was 61° (41-77°), similar to cNRX-1 (54°, 39-62°) and markedly different from mouse αNrxn1 AS4+ (97°, 95-148°) (**Table 1**). However, HA:cLNS1-5:mLNS6 AS4+ failed to exhibit axonal localization (**Figure 4D**), likely reflecting incompatibility of the *C. elegans* N-terminal region with mammalian axonal targeting mechanisms. To overcome this limitation, we generated a second chimera containing the mouse LNS1 domain linked to *C. elegans* LNS2-5 domains, followed by the remaining mouse αNrxn1 sequence, including mLNS6 AS4+ and intracellular domains (HA:mLNS1:cLNS2-5:mLNS6 AS4+) (**Figure 4C**). This chimera retained a cNRX-1-like extracellular organization with an LNS4 angle of 59° (47-72°) (**Table 1**), and was also successfully targeted to axons (**Figure 4D**). We therefore expressed HA:mLNS1:cLNS2-5:mLNS6 AS4+ and NL3Δ in NrxnTKO VGT3+ and CA1 pyramidal neurons, respectively, and performed triple whole-cell recordings. Notably, the chimera failed to enhance inhibitory synaptic transmission, providing strong evidence that cNRX-1-like extracellular structure is not capable of functional interaction with NL3Δ (**Figure 4E**). Taken together, these results indicate that αNrxn1 and cNRX-1 differ fundamentally in extracellular architecture and suggest that the characteristic αNrxn1 AS4+ conformation is required for functional inhibitory synapse formation with postsynaptic NL3Δ.

### The LNS4 domain is required for the L-shaped αNrxn1 extracellular conformation and NL3Δ-dependent synaptic function

Our chimera-based analyses suggested that the construct exhibiting a cNRX-1-like extracellular conformation is incompatible for functional interaction with NL3Δ. Whereas mouse αNrxn1 AS4+ adopts an L-shaped architecture, cNRX-1 assumes a distinct C-shaped conformation. In addition, our domain-deletion tests identified the mouse LNS4 domain as a critical determinant of functional interaction between αNrxn1 AS4+ and NL3Δ. We therefore hypothesized that the LNS4 domain is required to establish the characteristic αNrxn1 extracellular domain required for functional coupling to NL3Δ. To test this hypothesis, we generated a series of chimeric αNrxn1 constructs in which individual mouse LNS domains were replaced with the corresponding *C. elegans* domains (cLNS1, cLNS2, cLNS3, and cLNS4) and compared their predicted structures using AlphaFold3 and PyMOL (**Figure 5A, B, and Table 1**). Replacement of LNS1 or LNS2 produced only modest changes in the LNS4 angle compared with wild-type αNrxn1 AS4+, whereas replacement of LNS3 resulted in a more extended conformation (**Figure 5B**). In contrast, substitution of mouse LNS4 with cLNS4 produced the most dramatic structural alteration. The cLNS4:αNrxn1 AS4+ chimera adopted a compact conformation (38°), closely resembling cNRX-1 (54°). Consistent with this result, the cLNS4:αNrxn1 AS4+ chimera exhibited the largest change in overall ectodomain organization among the single-domain substitutions, displaying a whole-ectodomain RMSD of 35.4 Å (13.4-53.9 Å) relative to wild-type αNrxn1 AS4+ (**Table 1**). This difference exceeded the variability observed among independent AlphaFold3 predictions of the same sequence (15.5 Å, 3.5-37.7 Å), indicating that the conformational change associated with LNS4 replacement was greater than the intrinsic prediction variability of the model. Notably, despite this large alteration in overall architecture, the LNS2-LNS4 block remained highly similar to wild-type αNrxn1 (0.6 Å, 0.3-1.4 Å), indicating that replacement of LNS4 primarily rearranges the relative positioning of extracellular domains rather than disrupting local domain folding. Together, these computational analyses identify the mouse LNS4 domain as a key structural determinant that establishes and maintains the characteristic L-shaped αNrxn1 extracellular architecture.

**Figure 5.**
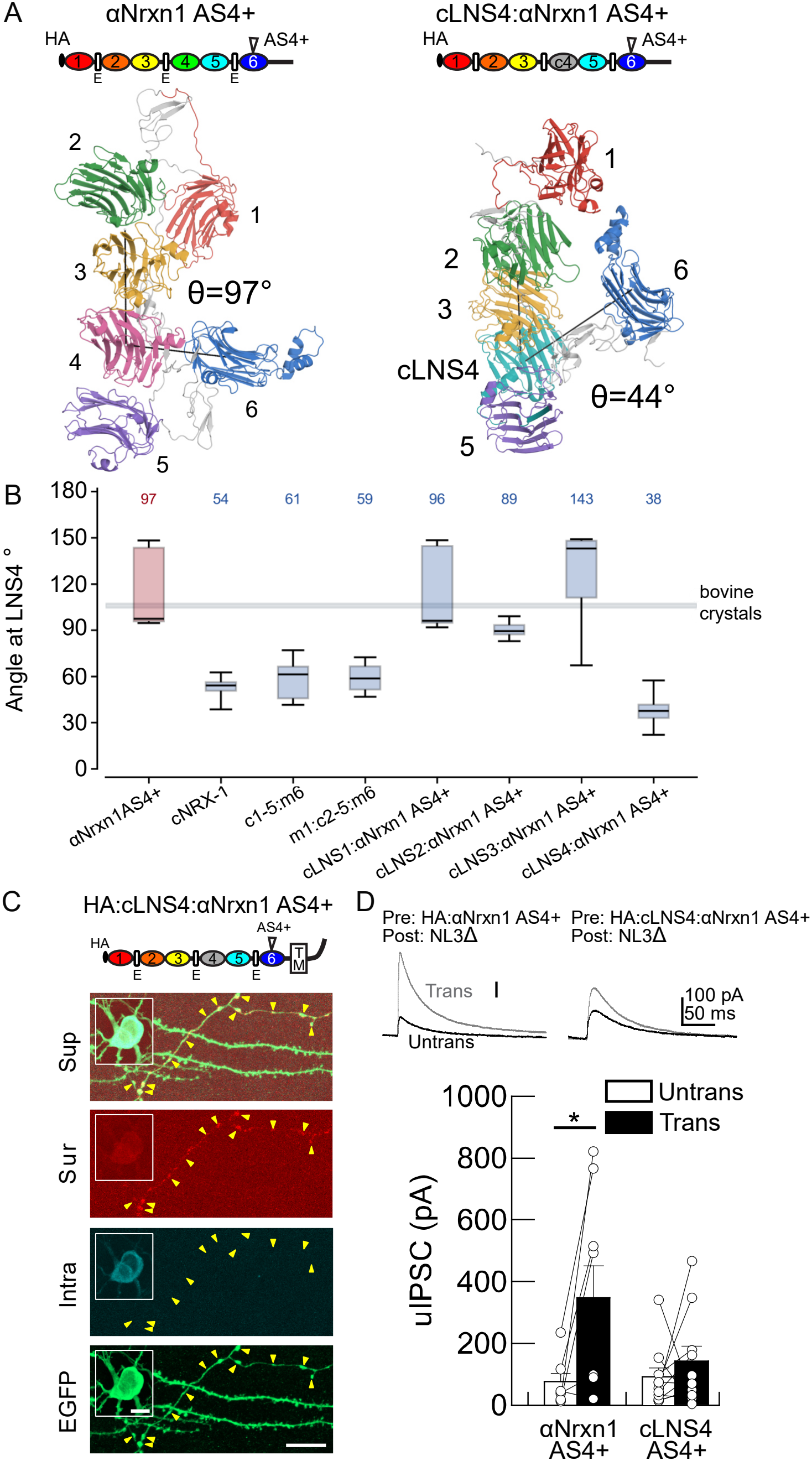
LNS4 domain establishes the αNrxn1 extracellular architecture required for the formation of functional inhibitory synapses with postsynaptic NL3Δ. **(A)** AlphaFold3-predicted models for αNrxn1 AS4+ (*left*) and cLNS4:αNrxn1 AS4+ (*right*). Θs were measured at LNS4 domain. Note that the substitution of mouse LNS4 to *C. elegans* LNS4 (cLNS4) is sufficient to change αNrxn1 protein conformation. **(B)** Quantification of the angle at LNS4 across 15 independent AlphaFold3 models. αNrxn1 AS4+ and cNRX-1 are shown together with Nrxn1 chimeras. The gray horizontal line indicates the angle measured from bovine αNrxn1 crystal structures (3QCW and 3POY). Note that replacement of LNS1 or LNS2 produced only modest effects on extracellular organization, whereas replacement of LNS4 generated the largest conformational change and shifted αNrxn1 to a cNRX-1-like architecture. Values represent the median and range of the 15 predicted models. **(C)** Triple immunofluorescence for surface HA (red), intracellular HA (cyan), and EGFP in the neurons expressing HA:cLNS4:αNrxn1 AS4+. Note that this construct is preferentially targeted to axonal tracks (yellow arrowheads). Scale bar, 10 µm. (D) *Left*, averaged sample uIPSC traces induced by HA:cLNS4:αNrxn1 AS4+ chimeric mutant transfected (gray) and untransfected (black) neurons. *Right*, summary of uIPSC amplitude. HA:αNrxn1 AS4+ data from Fig. 4 was also presented as these experiments were done at the same time. Number of cell pairs: HA:αNrxn1 AS4+ (9 pairs/6 mice) and HA:cLNS4:αNrxn1 AS4+ (10/4). The number of tested slice cultures is the same as that of cell pairs. Mann–Whitney U test.

To determine whether the LNS4-dependent structural rearrangement is required for synaptic function, we performed triple whole-cell recordings from presynaptic VGT3+ interneurons expressing HA:cLNS4:αNrxn1 AS4+ chimera-transfected, -untransfected VGT3+ interneurons, and postsynaptic CA1 pyramidal neurons expressing NL3Δ. This variant was able to translocate to the axonal segments (**Figure 5C**); however, in contrast to αNrxn1 AS4+, the HA:cLNS4:αNrxn1 AS4+ chimera failed to enhance inhibitory synaptic transmission (**Figure 5D**). Thus, replacement of the LNS4 domain is sufficient to abolish αNrxn1-dependent synaptic function. These findings demonstrate that the LNS4 domain is a critical determinant of αNrxn1 function and support a model in which the LNS4-dependent L-shaped extracellular conformation is required to establish a functional complex with postsynaptic NL3Δ at VGT3+ inhibitory synapses.

## Discussion

Nrxns and NLs are widely recognized as key trans-synaptic organizers of synapse formation and function. Although alternative splicing at Nrxn AS4 has long been known to influence interactions with NLs, it has remained unclear whether AS4-dependent regulation operates similarly across α- and βNrxn isoforms. In the present study, we combined electrophysiological analyses with AlphaFold3-based structural modeling to investigate the mechanisms underlying αNrxn1-NL3 signaling at VGT3+ interneuron-mediated inhibitory synapses. Our findings suggest that AS4-dependent regulation of NL3Δ cannot be explained solely by the presence of the splice insertion within LNS6. Instead, functional coupling to NL3Δ requires an αNrxn1-specific extracellular architecture that depends on the LNS4 domain.

Previous biochemical studies established that Nrxn-NL interactions are regulated by AS4 and demonstrated that many Nrxn and NL isoforms can bind one another in vitro with varying affinities (Boucard et al., 2005; Reissner et al., 2008; Koehnke et al., 2010). However, relatively little is known about the structural mechanisms underlying αNrxn1-NL3 interactions. Our results extend the current model by suggesting that AS4 functions within a broader αNrxn-specific structural context. Although both αNrxn1 and βNrxn1 contain the AS4-regulated LNS6 domain, only αNrxn1 AS4+ supported NL3Δ-dependent enhancement of inhibitory synaptic transmission. These findings indicate that the physiological consequences of AS4 splicing are determined not only by the local splice insertion itself but also by the overall molecular organization of the extracellular region.

Much of our current understanding of Nrxn-NL interactions has focused on LNS6 because it contains the AS4 insertion site and established NL-binding surfaces. Unexpectedly, our computational and functional analyses point to LNS4 as an essential component of the αNrxn1-NL3Δ signaling complex. Importantly, the effects of LNS4 are not readily explained as a simple binding determinant. Rather, our findings support a model in which LNS4 contributes to the overall organization of the extracellular region, thereby enabling productive interactions between αNrxn1 and NL3Δ. This structural role may explain why βNrxn1, despite containing the same LNS6 AS4+ sequence, is unable to support NL3Δ-dependent synaptic enhancement.

More broadly, our findings highlight a distinction between molecular binding and synaptic function. Biochemical studies using purified proteins have provided essential insight into Nrxn-NL interactions, yet binding affinity alone may not fully predict functional outcomes at synapses. The present results suggest that higher-order extracellular organization contributes to the ability of Nrxns and NLs to form signaling-competent complexes. We therefore propose that the three-dimensional configuration of the αNrxn1 extracellular domain represents an additional level of regulation that complements alternative splicing and ligand-binding specificity. Such a mechanism may help explain how a relatively limited number of adhesion molecules generate substantial synaptic diversity.

Our study also has implications for understanding NL3 splice isoform-specific signaling. We previously reported that NL3 splice variants differentially regulate inhibitory synaptic transmission in hippocampal pyramidal neurons. Because these splice variants alter the extracellular sequence of NL3, they may influence the structural interface recognized by αNrxn1. It will therefore be important to determine whether postsynaptic NL3 splicing modifies the conformation or stability of αNrxn1-NL3 complexes and whether distinct NL3 isoforms engage different Nrxn-dependent signaling mechanisms.

Despite significant homology across the three Nrxn genes, distinct functions for Nrxn1, Nrxn2, and Nrxn3 proteins have been reported. For instance, conditional Nrxn2 KO in the mouse hippocampus increases Shafer collateral synaptic transmission, suggesting suppressive roles in circuit formation (Lin et al., 2023). Nrxn1 and Nrxn3 have distinct sub-synaptic localizations at excitatory synapses (Lloyd et al., 2023). Structural comparisons of Nrxn1, 2, and 3 using Alphafold3 may reveal additional structural features underlying functional differences across Nrxn proteins.

Our identification of LNS4 as a critical determinant of αNrxn1 function is notable in light of human genetic studies. Rare missense variants within the αNrxn1 LNS4 domain, including D772G, T737M, and R856W, have been identified in individuals with ASD and schizophrenia and have been reported to alter αNrxn1 cell-surface expression and NL1 interactions (Ishizuka et al., 2020). These observations are consistent with our findings and suggest that disruption of LNS4-dependent extracellular organization may represent a pathogenic mechanism linking *Nrxn1* variation to neurodevelopmental disorders.

It should be noted that our structural model is based on AlphaFold3 predictions rather than experimentally determined full-length αNrxn1-NL3 structures. In addition, the models do not fully account for post-translational modifications, including glycosylation, that cannot be addressed by AlphaFold3 (Matsumata et al., 2025) and may influence extracellular interactions. Nevertheless, the close correspondence between structural predictions and multiple independent functional manipulations supports the biological relevance of the proposed model. Furthermore, our analyses focused specifically on αNrxn1 and NL3Δ at VGT3+ interneuron-mediated inhibitory synaptic transmission in CA1 pyramidal neurons. Whether similar structural mechanisms operate at other synapse types or with other neuroligin family members remains unknown.

To our surprise, despite conservation of overall domain organization, predicted structures of mouse αNrxn1 and *C. elegans* NRX-1 differed substantially, whereas the mouse and nematode neuroligin structures appeared highly conserved. Although these comparisons are solely computational, our findings point to extensive diversification of Nrxns across species, and suggest evolutionary alterations in the structure of the Nrxn extracellular domain. Our results also imply that *C. elegans* NRX-1 and NLG-1 may not be competent to form a functional complex, consistent with findings from a recent biochemical study (Nawrocka et al., 2026). This would suggest that functional interaction between Nrxn and NL may have been more recently evolutionarily acquired. It will be interesting to determine the evolutionary stage at which Nrxn and NL structural and functional interactions are achieved.

Our findings identify an αNrxn1-specific structural mechanism that underlies NL3Δ-dependent regulation at inhibitory synapses. Rather than functioning as an independent molecular switch, AS4 insertion appears to act within a larger extracellular framework whose organization depends on the LNS4 domain. These results suggest that higher-order protein architecture is a key determinant of neurexin function and provide a structural framework for understanding how neurexin diversity is translated into synapse-specific signaling.

## Materials and Methods

### Animal and organotypic slice culture preparation

All animal protocols were approved by the Institutional Animal Care and Use Committee at the University of Massachusetts Chan Medical School. Organotypic hippocampal slice cultures were prepared from postnatal 4- to 6-day-old mice of either sex, as described previously (Stoppini et al., 1991). VGT3+ neuron-specific Nrxn triple knockout mouse line was established by crossing VGT3^Cre^ (Jax #018147), Ai8 TdTomato reporter line (Jax #007905) and Nrxn1/2/3^f/f^ mouse line (Uemura et al., 2022).

### DNA constructs

Enhanced green fluorescent protein (EGFP, Clontech), Tag-blue fluorescent protein (Tag-BFP, Evrogen), *NL3Δ, αNrxn1 AS4±, βNrxn1 AS4±,* and *C. elegans Nrx-1* (gift from Dr. Peri Kurshan) genes were subcloned into a pCAG vector. The chimeric HA-tagged *C. elegans Nrx-1* with mouse *αNrxn1* was constructed by PCR- and Gibson assembly-based methods. The *αNrxn1* deletion mutants were also generated in a similar fashion. The full AS configuration of the *αNrxn1* and *βNrxn1* clones were *αNrxn1(AS1-, AS2-, AS3+, AS4±, AS5+* and *AS6-)* and *βNrxn1(AS4±, AS5+* and *AS6-)*.

### Single-cell electroporation

A detailed protocol is described in our recent publication (Keener et al., 2020a, b). Briefly, the slice cultures were perfused with filter-sterilized tetrodotoxin (0.001mM, TTX, Hello Bio Inc) contained in aCSF. Plasmids were dissolved in the diethyl pyrocarbonate-treated internal solution that consisted of (in mM): 140 K-methanesulfonate, 0.2 EGTA, 2 MgCl2 and 10 HEPES, pH adjusted to 7.3 with KOH. Patch pipettes (4.5 – 8.0 MΩ) were each filled with plasmids containing either tag-BFP and *Nrxn* or EGFP and *NL3Δ* (0.005-0.01 µg/µl for each plasmid). One of two neighboring VGT3/RFP neurons in the hippocampal st. oriens region was electroporated tagBFP/Nrxn plasmids, while *GFP*/*NL3Δ* was electroporated into pyramidal neurons near the electroporated VGT3/RFP neuron. A single electrical pulse train (amplitude: -4 V, square pulse, train: 400 ms, frequency: 100 Hz, pulse width: 500 µs) was applied to the target neurons. Two days after electroporation, electrophysiology and immunohistochemistry were performed.

### Electrophysiology

Simultaneous triple whole-cell voltage- and current-clamp recordings were performed on one postsynaptic pyramidal neuron and two presynaptic VGT3+ interneurons, respectively. *NL3Δ* and *Nrxn* clones were transfected at DIV6-9 and subjected to recordings two days after electroporation. The extracellular solution for recording consisted of (in mM): 119 NaCl, 2.5 KCl, 4 CaCl_2_, 4 MgCl_2_, 26 NaHCO_3_, 1 NaH_2_PO_4_, 11 glucose, 0.05 DL-APV, and 0.003 NBQX (Abcam), gassed with 5% CO_2_ and 95% O_2_, pH 7.4. Thick-walled borosilicate glass pipettes were pulled to a resistance of 2.5 – 6 MΩ. Whole-cell voltage clamp recordings were performed with the internal solution containing (in mM): 115 cesium methanesulfonate, 20 CsCl, 10 HEPES, 2.5 MgCl_2_, 4 ATP disodium salt, 0.4 guanosine triphosphate trisodium salt, 10 sodium phosphocreatine, and 0.6 EGTA, adjusted to pH 7.25 with CsOH. For current-clamp recordings, cesium in the internal solution was substituted with potassium and the pH was adjusted with KOH. GABA_A_ receptor-mediated inhibitory postsynaptic currents (IPSCs) were measured at *V*hold ± 0 mV. Twenty to thirty consecutive stable postsynaptic currents were evoked at 0.1 Hz by injecting current (1 nA) in two presynaptic interneurons. Recordings were performed using a MultiClamp 700B amplifier and Digidata 1440, digitized at 10 kHz and filtered at 4 kHz with a low-pass filter. Data were acquired and analyzed using pClamp (Molecular Devices).

### Immunohistochemistry

Surface expression of HA-Nrxn1 clones was analyzed by a similar procedure to that we took before (Mao et al., 2018). Briefly, EGFP and HA-Nrxn1 were electroporated to CA1 neurons in slice cultures. Importantly, this approach requires electroporating HA-Nrxn1 to the surface of neurons located in slice cultures because of the difficulty of antibody penetration under live-tissue conditions for the cell surface HA staining. Since most of VGT3+ neurons were located in deep layers from the slice culture surface, we electroporated EGFP and HA-Nrxn1s to pyramidal neurons located at the slice culture surface. Two days after transfection, surface HA-Nrxn1s in live neurons were labeled by bath application of rabbit anti-HA antibody contained culture media [CST, C29F4: #3724, 1/500] for 30 minutes, followed by fixation with 4% paraformaldehyde (PFA) and 4% sucrose. After permeabilization of fixed slice cultures, rat anti-HA antibody (Roch, 3F10: 11 867 423 001, 1/500) was applied to label intracellular HA-Nrxn1s. Surface and intracellular HA signals were visualized by mouse Cy3 (Jackson Immuno Res.) and rabbit Alexa 647 (Jackson Immuno Res.) secondary antibodies, respectively. Images of 1024 x 1024 pixels were taken using a confocal microscope (Zeiss LSM 900 with Axio Imager Z2) with a 63X objective (NA 1.4), with sequential acquisition settings. The z-stack images were taken at 0.35 µm depth intervals and a pixel size of 100 nm. Imaging was performed in 3 independent preparations, and 2-6 cells per condition were analyzed for each preparation using ImageJ.

### Computational Modeling

The extracellular domains of mouse αNrxn1, *C. elegans* NRX-1, mutant αNrxn1 constructs, and mouse NL3Δ used in this study were based on constructs described previously(Kurshan et al., 2018; Uchigashima et al., 2020b; Uchigashima et al., 2020a). Structural models of αNrxn1 AS4+, NL3Δ, and the αNrxn1 AS4+-NL3Δ complex were generated using AlphaFold3 (Abramson et al., 2024a, b). Models shown in **Figures 2A–2C** and **4B** were generated with the AlphaFold Server (https://alphafoldserver.com). All quantitative analyses (Figure **2D** contact analysis, **4A, 4C** and **5**, **Tables 1 and 2**) used AlphaFold3 v3.0.0 run locally with the default data pipeline, three random seeds, and five diffusion samples per seed, giving 15 models per construct. For comparisons with experimentally determined structures (αNrxn1: PDB IDs 3POY and 3QCW; NL3: PDB 7CEE), a representative model closest to the ensemble median was selected for visualization and RMSD calculation. Structural similarity was quantified using Cα RMSD following structural superposition with the PyMOL super command. For structural comparisons in **Figures 4A, 4C, and 5**, AlphaFold3 v3.0.0 was run using the default data pipeline with three random seeds and five diffusion samples per seed, generating 15 independent models for each construct. To quantify overall ectodomain organization, we defined an “LNS4 angle” using the center of mass of the LNS4 domain as the vertex, with vectors extending toward the combined LNS2-LNS3 domains and the LNS6 domain. Angles were measured directly from each model without structural superposition. RMSD values were calculated for either the LNS2-LNS4 block or the entire LNS1-LNS6 ectodomain as indicated. For analyses based on 15 independent models, RMSD values are reported as the median and range across all pairwise comparisons. For αNrxn1 AS4+ and NL3Δ contact analysis, contacts between αNrxn1 and NL3Δ were defined as any neurexin heavy atom within 5.0 Å of any NL3Δ heavy atom and were counted per residue and per LNS domain across the 15 co-folded models. All protein sequences used for structural modeling are provided in the **Supplemental Information**.

### Statistical analyses

Results are reported as mean ± SEM. Statistical significance, set at p < 0.05, was evaluated by two-way ANOVA with *post hoc* Tukey for multiple comparisons, Mann-Whitney U-test and Student’s t-test for two-group comparisons. Structural measurements are median with range across models or model pairs.

## Acknowledgments

This work was supported by grants from the National Institutes of Health Grants (R01MH130582 to K.F. and R01NS064263 to MMF), the Global Collaborative Research Project of Brain Research Institute, Niigata University (G2905 to K.F.). We thank Dr. Peri Kurshan for sharing the *C. elegans nrx-1* clone. We thank Drs. Shuya Fukai and Atsushi Yamagata for comments on an earlier draft of the manuscript.

## Author contributions

Y.R. and K.F. designed this research. Y.R., D.S., D.M.R., A.S, T.Y, and K.F. performed the experiments and analyzed the data. Y.R., M.U., M.A., T.U., T,Y., M.F, and K.F. wrote the paper.

## Supplemental Information

Neurexin (Nrxn) and neuroligin (NL) protein sequences used for AlphaFold3 modeling and PyMOL analysis. Each sequence is given exactly as it was modeled: the signal peptide and the transmembrane and intracellular regions are not included. Highlighted stretches are the domain cores used for the structural measurements, and unhighlighted residues are linkers. Domains of C. elegans origin carry the prefix c.

### Wild-type Nrxn and NL protein sequences

#### Mouse αNeurexin1 AS4+ (αNrxn1 AS4+), 1284 residues

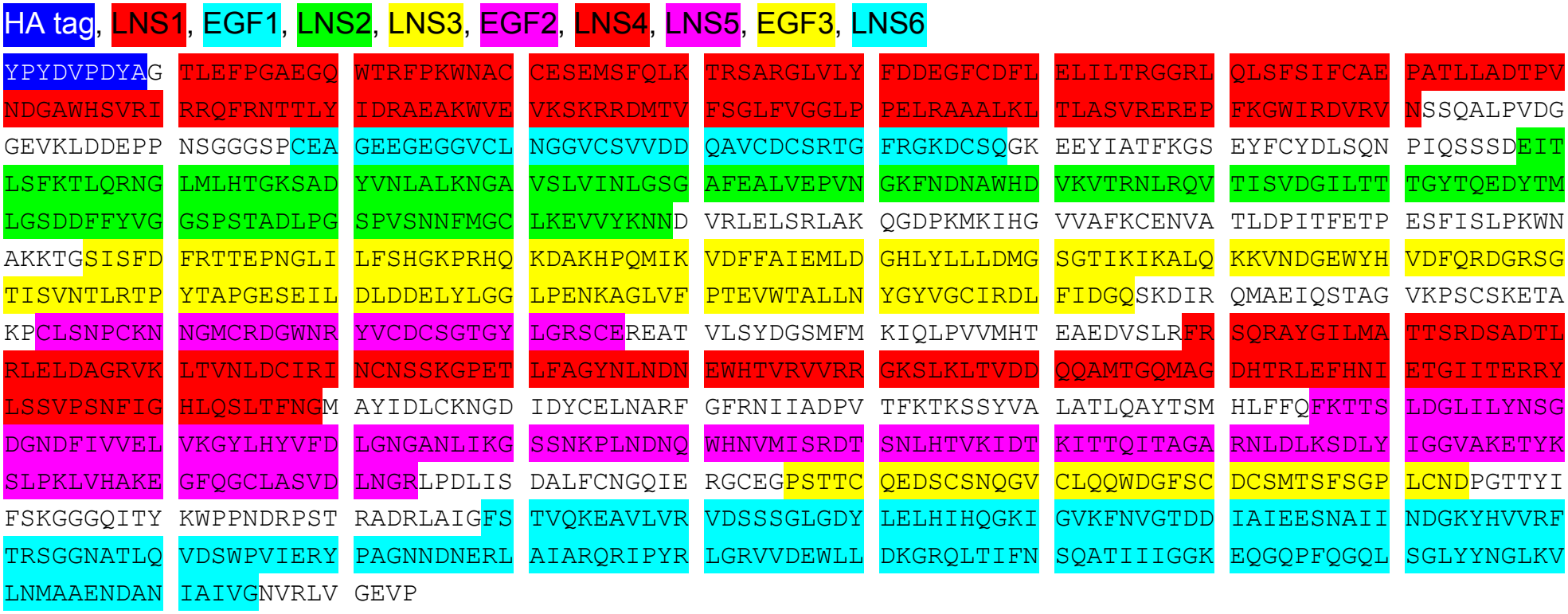

#### C. elegans Neurexin1 (cNRX-1), 1404 residues

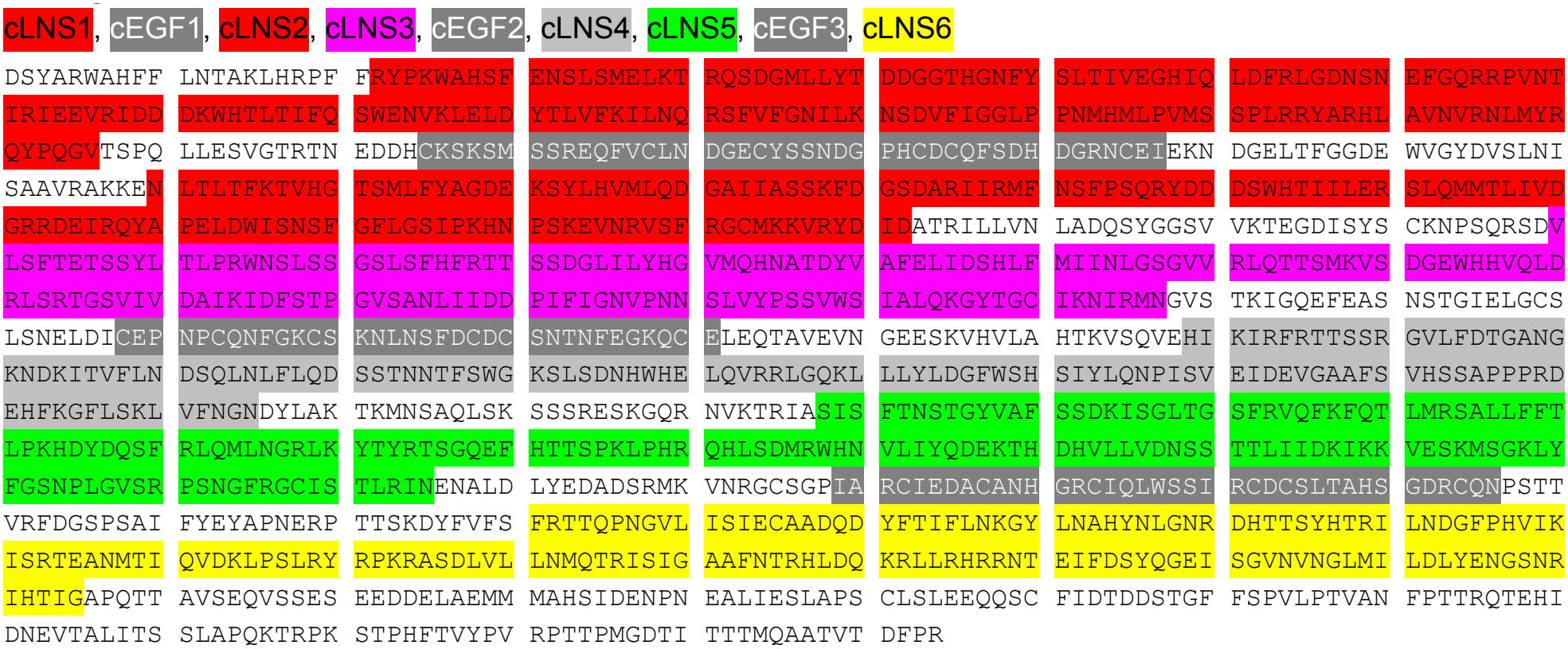

#### Mouse Neuroligin3 delta (NL3Δ), 632 residues

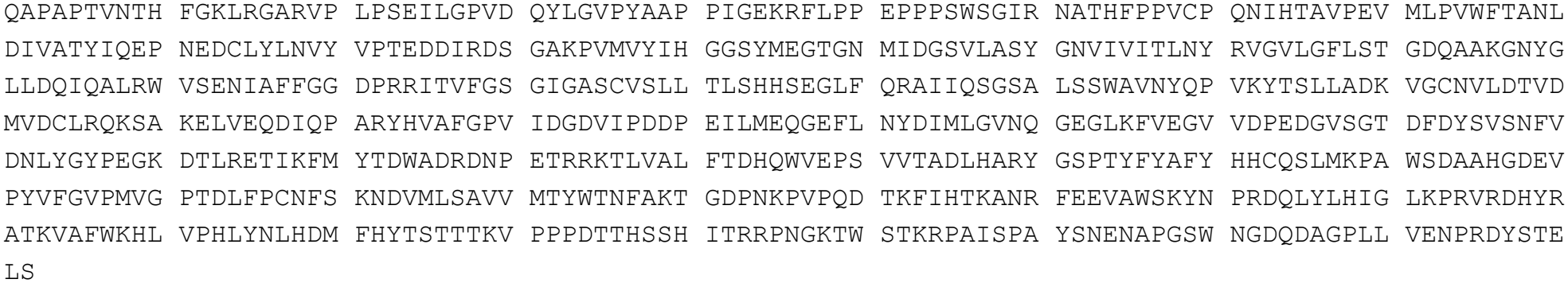

#### C. elegans Neuroligin1 (cNLG-1), UniProt Q9XTG1 residues 19–690, 672 residues

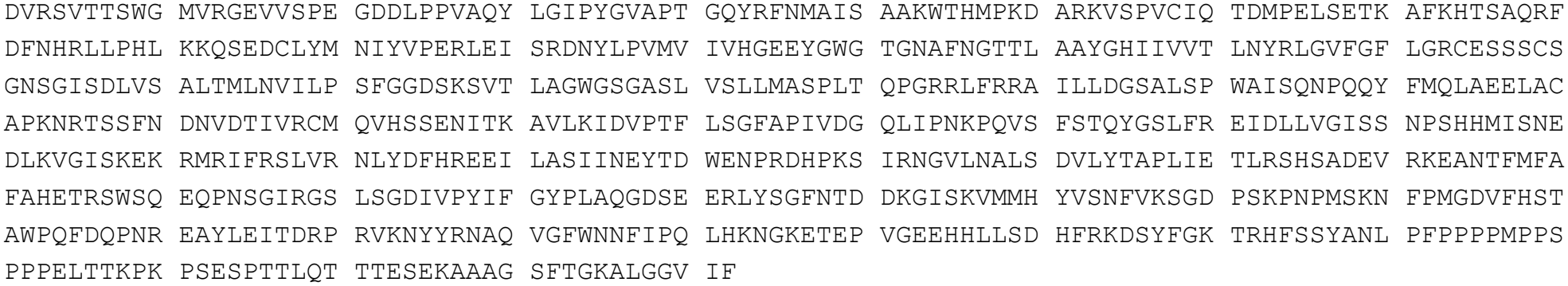

### Chimera Nrxn protein sequences

#### cLNS1-5:mLNS6 αNrxn1 AS4+ (c1-5:m6), 1292 residues

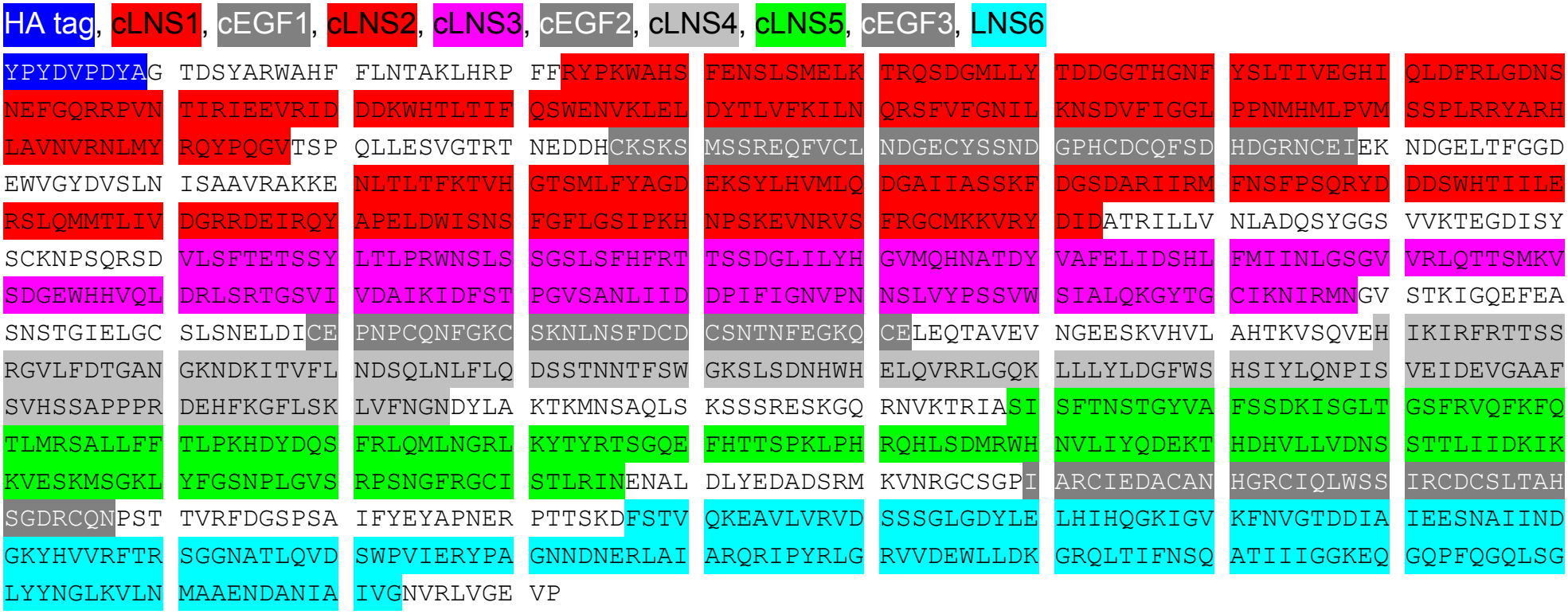

#### mLNS1:cLNS2-5:mLNS6 αNrxn1 AS4+ (m1:c2-5:m6), 1272 residues

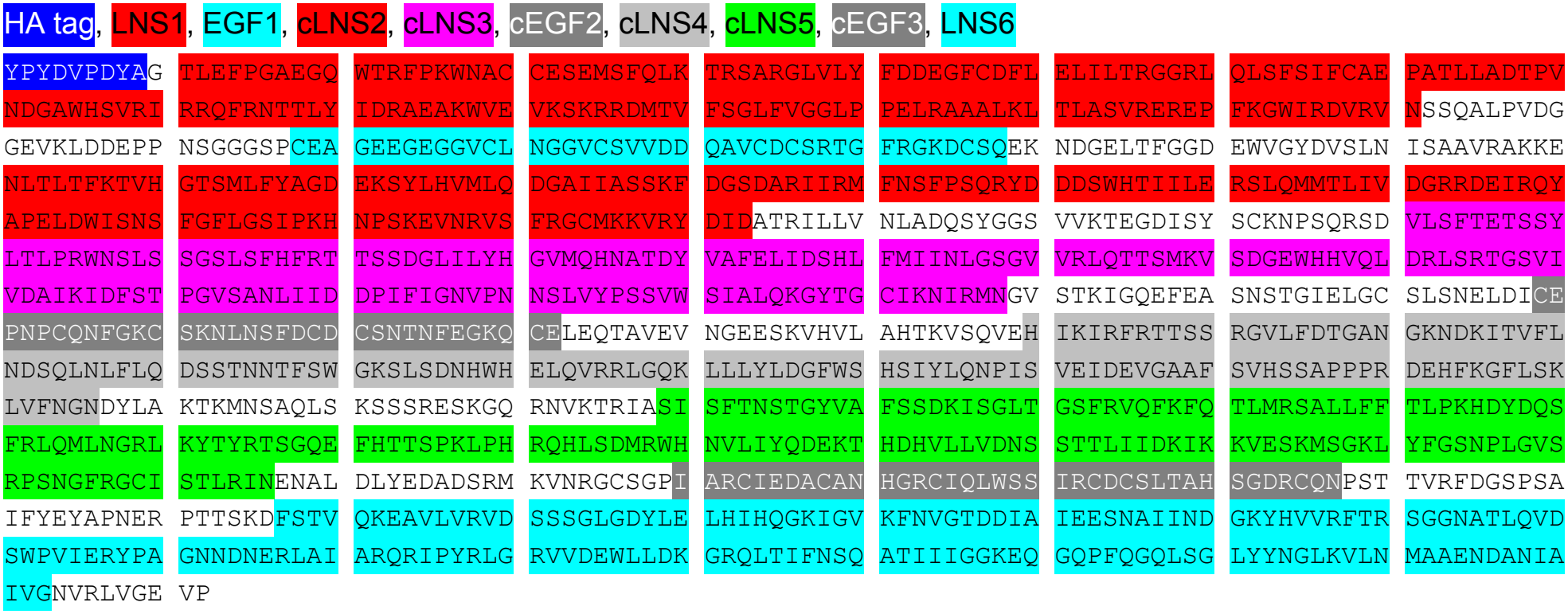

#### cLNS1:αNrxn1 AS4+, 1302 residues

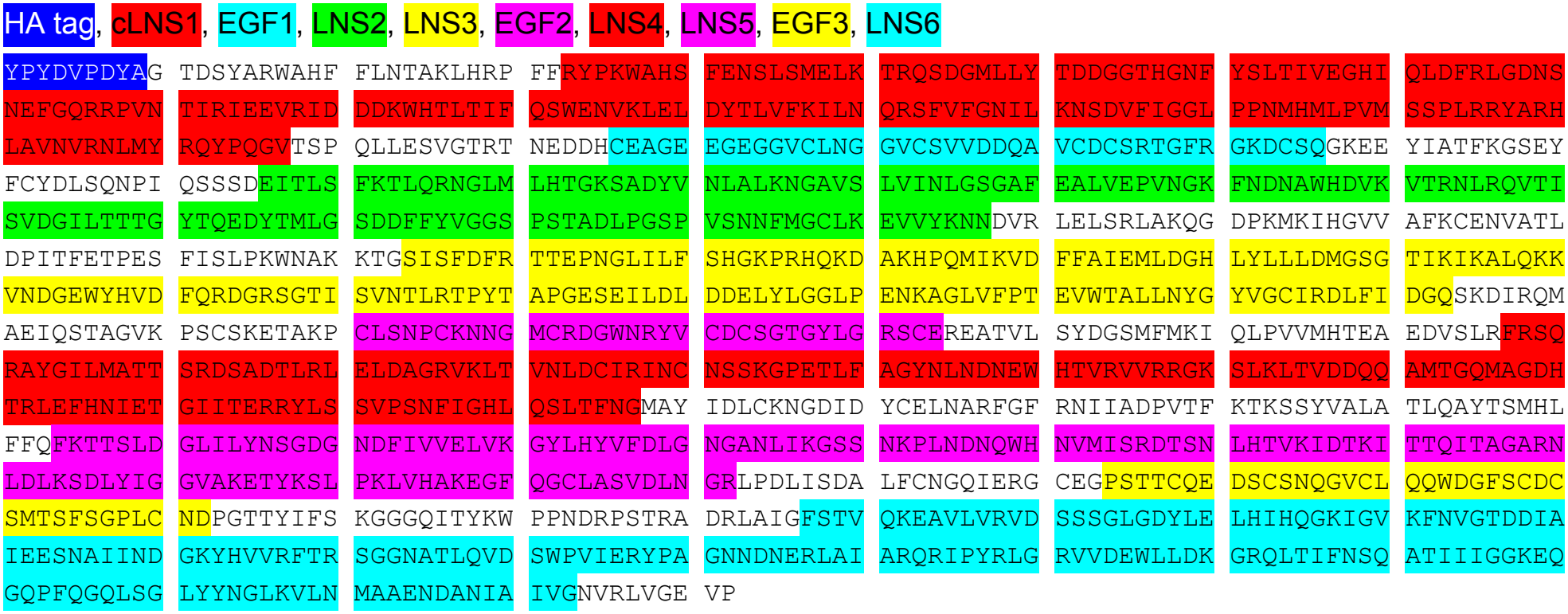

#### cLNS2:αNrxn1 AS4+, 1269 residues

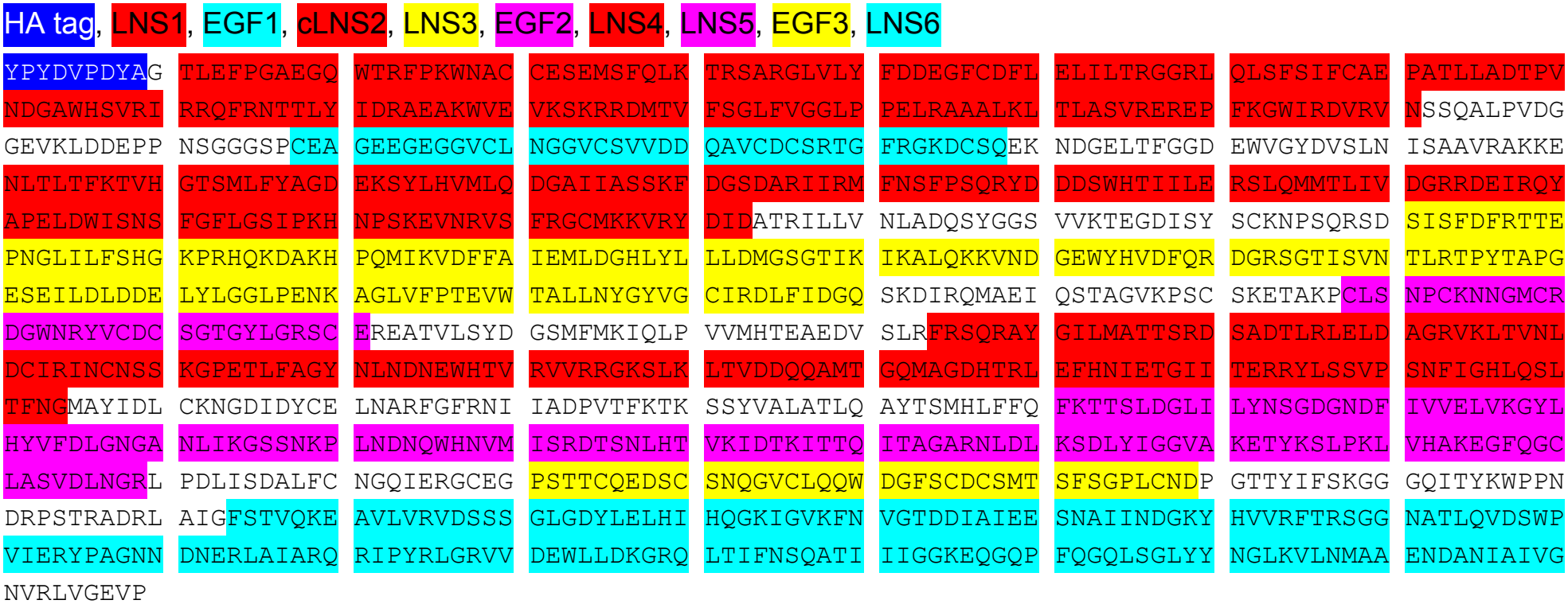

#### cLNS3:αNrxn1 AS4+, 1278 residues

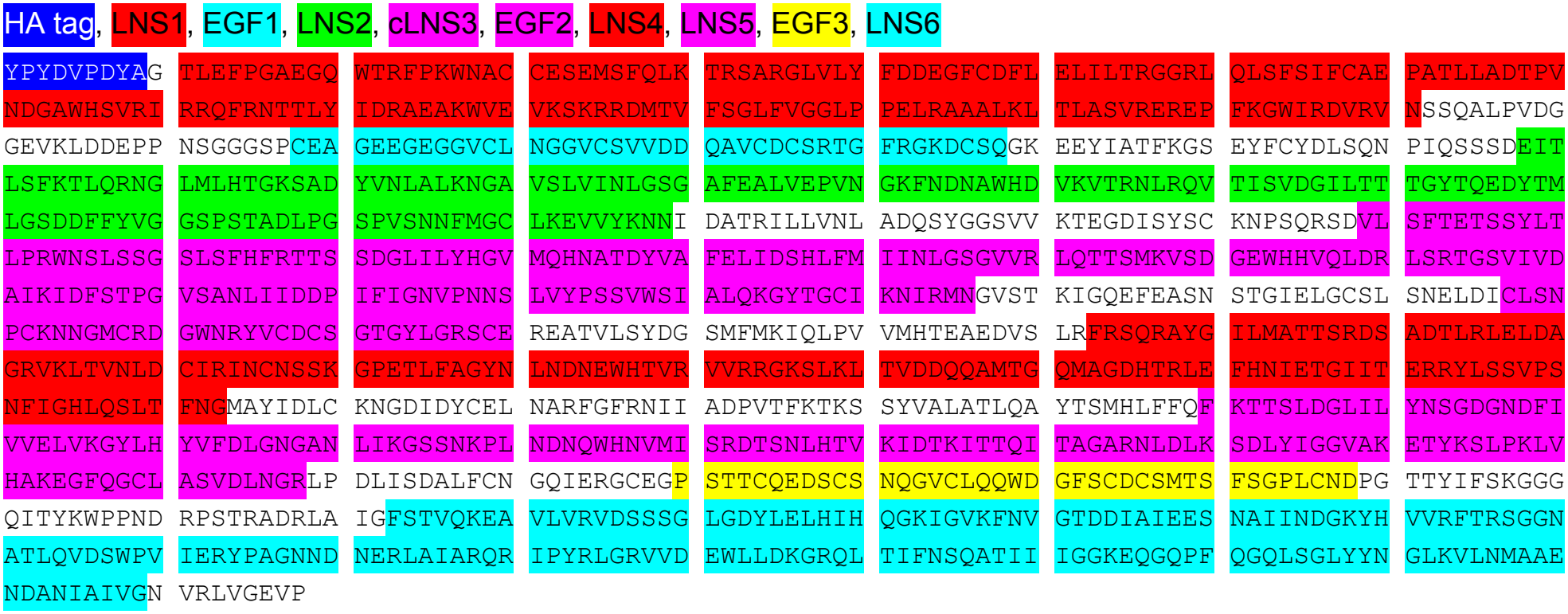

#### cLNS4:αNrxn1 AS4+, 1253 residues

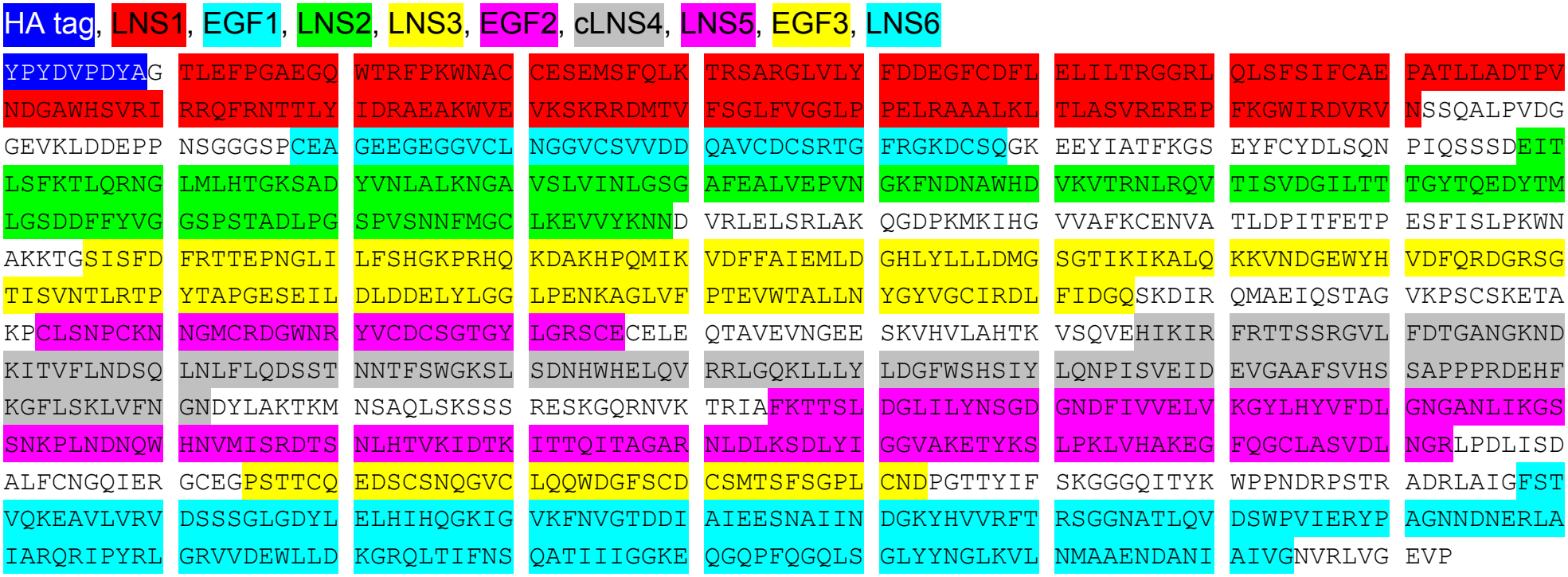

## Notes

### Competing Interest Statement

The authors have declared no competing interest.

## References

Abramson J et al. (2024a) Accurate structure prediction of biomolecular interactions with AlphaFold 3. Nature 630:493–500.

Abramson J et al. (2024b) Addendum: Accurate structure prediction of biomolecular interactions with AlphaFold 3. Nature 636:E4.

Arac D, Boucard AA, Ozkan E, Strop P, Newell E, Sudhof TC, Brunger AT (2007) Structures of neuroligin-1 and the neuroligin-1/neurexin-1 beta complex reveal specific protein-protein and protein-Ca2+ interactions. Neuron 56:992–1003.

Bangash MA et al. (2011) Enhanced polyubiquitination of Shank3 and NMDA receptor in a mouse model of autism. Cell 145:758–772.

Baudouin SJ, Gaudias J, Gerharz S, Hatstatt L, Zhou K, Punnakkal P, Tanaka KF, Spooren W, Hen R, De Zeeuw CI, Vogt K, Scheiffele P (2012) Shared synaptic pathophysiology in syndromic and nonsyndromic rodent models of autism. Science 338:128–132.

Boucard AA, Chubykin AA, Comoletti D, Taylor P, Sudhof TC (2005) A splice code for trans-synaptic cell adhesion mediated by binding of neuroligin 1 to alpha- and beta-neurexins. Neuron 48:229–236.

Budreck EC, Scheiffele P (2007) Neuroligin-3 is a neuronal adhesion protein at GABAergic and glutamatergic synapses. Eur J Neurosci 26:1738–1748.

Chen F, Venugopal V, Murray B, Rudenko G (2011) The structure of neurexin 1alpha reveals features promoting a role as synaptic organizer. Structure 19:779–789.

Comoletti D, Miller MT, Jeffries CM, Wilson J, Demeler B, Taylor P, Trewhella J, Nakagawa T (2010) The macromolecular architecture of extracellular domain of alphaNRXN1: domain organization, flexibility, and insights into trans-synaptic disposition. Structure 18:1044–1053.

Fuccillo MV, Foldy C, Gokce O, Rothwell PE, Sun GL, Malenka RC, Sudhof TC (2015) Single-Cell mRNA Profiling Reveals Cell-Type-Specific Expression of Neurexin Isoforms. Neuron 87:326–340.

Gorecki DC, Szklarczyk A, Lukasiuk K, Kaczmarek L, Simons JP (1999) Differential seizure-induced and developmental changes of neurexin expression. Mol Cell Neurosci 13:218–227.

Hara K et al. (2014) Genome-wide association study identifies three novel loci for type 2 diabetes. Hum Mol Genet 23:239–246.

Hoon M, Soykan T, Falkenburger B, Hammer M, Patrizi A, Schmidt KF, Sassoe-Pognetto M, Lowel S, Moser T, Taschenberger H, Brose N, Varoqueaux F (2011) Neuroligin-4 is localized to glycinergic postsynapses and regulates inhibition in the retina. Proc Natl Acad Sci U S A 108:3053–3058.

Ishizuka K, Yoshida T, Kawabata T, Imai A, Mori H, Kimura H, Inada T, Okahisa Y, Egawa J, Usami M, Kushima I, Morikawa M, Okada T, Ikeda M, Branko A, Mori D, Someya T, Iwata N, Ozaki N (2020) Functional characterization of rare NRXN1 variants identified in autism spectrum disorders and schizophrenia. J Neurodev Disord 12:25.

Keener DG, Cheung A, Futai K (2020a) Single-Cell Electroporation across Different Organotypic Slice Culture of Mouse Hippocampal Excitatory and Class-Specific Inhibitory Neurons. J Vis Exp.

Keener DG, Cheung A, Futai K (2020b) A highly efficient method for single-cell electroporation in mouse organotypic hippocampal slice culture. J Neurosci Methods 337:108632.

Koehnke J, Katsamba PS, Ahlsen G, Bahna F, Vendome J, Honig B, Shapiro L, Jin X (2010) Splice form dependence of beta-neurexin/neuroligin binding interactions. Neuron 67:61–74.

Kurshan PT, Merrill SA, Dong Y, Ding C, Hammarlund M, Bai J, Jorgensen EM, Shen K (2018) gamma-Neurexin and Frizzled Mediate Parallel Synapse Assembly Pathways Antagonized by Receptor Endocytosis. Neuron 100:150–166 e154.

Lin PY, Chen LY, Jiang M, Trotter JH, Seigneur E, Sudhof TC (2023) Neurexin-2: An inhibitory neurexin that restricts excitatory synapse formation in the hippocampus. Sci Adv 9:eadd8856.

Lloyd BA, Han Y, Roth R, Zhang B, Aoto J (2023) Neurexin-3 subsynaptic densities are spatially distinct from Neurexin-1 and essential for excitatory synapse nanoscale organization in the hippocampus. Nat Commun 14:4706.

Mao W, Salzberg AC, Uchigashima M, Hasegawa Y, Hock H, Watanabe M, Akbarian S, Kawasawa YI, Futai K (2018) Activity-Induced Regulation of Synaptic Strength through the Chromatin Reader L3mbtl1. Cell Rep 23:3209–3222.

Matsumata M, Hirao K, Kobayashi T, Handa T, Zhou Y, Sugiyama T, Kakinuma H, Islam T, Kobayashi Y, Huang AJ, Kasaragod DK, McHugh TJ, Okamoto H (2025) The habenula-interpeduncular nucleus-median raphe pathway regulates the outcome of social dominance conflicts in mice. Curr Biol 35:2064–2077 e2069.

Miller MT, Mileni M, Comoletti D, Stevens RC, Harel M, Taylor P (2011) The crystal structure of the alpha-neurexin-1 extracellular region reveals a hinge point for mediating synaptic adhesion and function. Structure 19:767–778.

Missler M, Fernandez-Chacon R, Sudhof TC (1998) The making of neurexins. J Neurochem 71:1339–1347.

Muirhead CS, Reddy KC, Guerra S, Rieger M, Hart MP, Srinivasan J, Chalasani SH (2024) Neurexin drives Caenorhabditis elegans avoidance behavior independently of its post-synaptic binding partner neuroligin. G3 (Bethesda) 14.

Nawrocka WI, Cheng S, Hao B, Rosen MC, Cortes E, Baltrusaitis EE, Aziz Z, Tang LTH, Kovacs IA, Ozkan E (2026) Nematode extracellular protein interactome expands connections between signaling pathways. Cell Genom:101161.

Oliver D, Ramachandran S, Philbrook A, Lambert CM, Nguyen KCQ, Hall DH, Francis MM (2022a) Correction: Kinesin-3 mediated axonal delivery of presynaptic neurexin stabilizes dendritic spines and postsynaptic components. PLoS Genet 18:e1010291.

Oliver D, Ramachandran S, Philbrook A, Lambert CM, Nguyen KCQ, Hall DH, Francis MM (2022b) Kinesin-3 mediated axonal delivery of presynaptic neurexin stabilizes dendritic spines and postsynaptic components. PLoS Genet 18:e1010016.

Philbrook A, Ramachandran S, Lambert CM, Oliver D, Florman J, Alkema MJ, Lemons M, Francis MM (2018) Neurexin directs partner-specific synaptic connectivity in C. elegans. Elife 7.

Puschel AW, Betz H (1995) Neurexins are differentially expressed in the embryonic nervous system of mice. J Neurosci 15:2849–2856.

Reissner C, Klose M, Fairless R, Missler M (2008) Mutational analysis of the neurexin/neuroligin complex reveals essential and regulatory components. Proc Natl Acad Sci U S A 105:15124– 15129.

Schreiner D, Nguyen TM, Russo G, Heber S, Patrignani A, Ahrne E, Scheiffele P (2014) Targeted combinatorial alternative splicing generates brain region-specific repertoires of neurexins. Neuron 84:386–398.

Song JY, Ichtchenko K, Sudhof TC, Brose N (1999) Neuroligin 1 is a postsynaptic cell-adhesion molecule of excitatory synapses. Proc Natl Acad Sci U S A 96:1100–1105.

Sterky FH, Trotter JH, Lee SJ, Recktenwald CV, Du X, Zhou B, Zhou P, Schwenk J, Fakler B, Sudhof TC (2017) Carbonic anhydrase-related protein CA10 is an evolutionarily conserved pan-neurexin ligand. Proc Natl Acad Sci U S A 114:E1253–E1262.

Stoppini L, Buchs PA, Muller D (1991) A simple method for organotypic cultures of nervous tissue. J Neurosci Methods 37:173–182.

Tabuchi K, Sudhof TC (2002) Structure and evolution of neurexin genes: insight into the mechanism of alternative splicing. Genomics 79:849–859.

Takacs VT, Freund TF, Nyiri G (2013) Neuroligin 2 is expressed in synapses established by cholinergic cells in the mouse brain. PLoS One 8:e72450.

Treutlein B, Gokce O, Quake SR, Sudhof TC (2014) Cartography of neurexin alternative splicing mapped by single-molecule long-read mRNA sequencing. Proc Natl Acad Sci U S A 111:E1291–1299.

Uchigashima M, Ohtsuka T, Kobayashi K, Watanabe M (2016) Dopamine synapse is a neuroligin-2-mediated contact between dopaminergic presynaptic and GABAergic postsynaptic structures. Proc Natl Acad Sci U S A 113:4206–4211.

Uchigashima M, Leung M, Watanabe T, Cheung A, Le T, Pallat S, Dinis ALM, Watanabe M, Kawasawa YI, Futai K (2020a) Neuroligin3 splice isoforms shape inhibitory synaptic function in the mouse hippocampus. J Biol Chem 295:8589–8595.

Uchigashima M, Konno K, Demchak E, Cheung A, Watanabe T, Keener DG, Abe M, Le T, Sakimura K, Sasaoka T, Uemura T, Imamura Kawasawa Y, Watanabe M, Futai K (2020b) Specific Neuroligin3-alphaNeurexin1 signaling regulates GABAergic synaptic function in mouse hippocampus. Elife 9.

Uemura T, Suzuki-Kouyama E, Kawase S, Kurihara T, Yasumura M, Yoshida T, Fukai S, Yamazaki M, Fei P, Abe M, Watanabe M, Sakimura K, Mishina M, Tabuchi K (2022) Neurexins play a crucial role in cerebellar granule cell survival by organizing autocrine machinery for neurotrophins. Cell Rep 39:110624.

Ullrich B, Ushkaryov YA, Sudhof TC (1995) Cartography of neurexins: more than 1000 isoforms generated by alternative splicing and expressed in distinct subsets of neurons. Neuron 14:497– 507.

Varoqueaux F, Jamain S, Brose N (2004) Neuroligin 2 is exclusively localized to inhibitory synapses. Eur J Cell Biol 83:449–456.

